# Multi-scale subtyping of autism heterogeneity: Integration of genes, brain networks, and behavior

**DOI:** 10.64898/2026.12.22.775877

**Authors:** Chloe Retika, Leonardo Sportelli, Anagha Dogiparthi, Tamoghna Chattopadhyay, Paul M. Thompson, Allison Jack, Nadine Gaab, Raphael A. Bernier, Sara Jane Webb, James C. McPartland, Jeff Eilbott, Jennifer K. Lowe, John D. Van Horn, Kevin A. Pelphrey, Daniel H. Geschwind, Susan Y. Bookheimer, Shulamite A. Green, Leanna M. Hernandez, Katherine E. Lawrence, Mirella Dapretto, the GENDAAR Consortium

## Abstract

Individuals with autism vary profoundly in symptom severity, co-occurring psychiatric symptoms, and underlying neurobiology. This heterogeneity persists among autistic youth with IQ above 70, underscoring the value of subtyping this population independently of intellectual disability. Prior subtyping studies have largely integrated one or two modalities and focused on core autism traits, overlooking co-occurring psychopathology. Here, we investigated whether integrating neural, genetic, and clinical measures can resolve this heterogeneity into latent subgroups and reveal differences that pooled comparisons would otherwise miss. To capture inter-subject similarity, we applied Similarity Network Fusion (SNF) to resting-state functional MRI (rsfMRI) connectivity, polygenic scores, and clinical measures of both core autism and comorbid traits from 116 autistic youth with cognitive skills in the average range or above. We used *metaSNF* to generate 800 hyperparameter configurations and selected the most stable solution using unsupervised meta-clustering and subsampling stability. The top solution split participants into two clusters along a behavioral severity axis not explained by full-scale IQ. The more behaviorally impacted cluster showed higher connectivity between Central Executive and Salience Networks nodes and higher polygenic liability for major depression. The clusters were externally validated on held-out measures on the Autism Diagnostic Interview–Revised and the Vineland Adaptive Behavior Scales. In canonical case-control analyses, the connectivity difference was obfuscated, and the elevated depression liability in the autism group was driven by one cluster alone. These findings show that multi-scale subtyping that includes co-occurring symptoms can reveal neurobiological differences that group-level comparisons miss, providing a mechanistic framework for subtyping autism.

## Introduction

Autism is defined by persistent difficulties in social communication alongside restricted, repetitive patterns of behavior and interests and atypical processing of sensory information (American Psychiatric Association, 2013). However, symptom severity, co-occurring psychopathology, and functional outcome range enormously among autistic individuals who share the same categorical diagnosis and level of cognitive ability (Elton et al., 2016). For example, although IQ is among the strongest predictors of outcome <u>(Mason et al., 2021)</u>, it leaves most of the variance in everyday functioning unexplained even among autistic individuals without intellectual disability <u>(Furnier et al., 2024; Kraper et al., 2017;</u> <u>Tillmann et al., 2019)</u>. Stratifying autism by intellectual disability alone is therefore unlikely to account for this behavioral variability: autistic youth with an IQ above 70 often function below IQ-predicted levels <u>(McQuaid et al., 2021)</u> and fall into distinct sensory-processing subgroups <u>(Shulman et al., 2026)</u>. The genetic architecture and brain basis of autism are likewise heterogeneous, suggesting that autism etiology is underpinned by multiple mechanisms that no single measure can comprehensively capture (Libero et al., 2015; Perets et al., 2026). This variability is increasingly and widely recognized as a substantive property of autism, with evidence pointing to multiple developmental etiologies converging on a common diagnostic endpoint (Duan et al., 2025; Perets et al., 2026; Warrier et al., 2022; Willsey et al., 2022; Zhou et al., 2022). Such heterogeneity complicates diagnosis and the development of effective, individualized supports (Feczko et al., 2018; Rudie & Dapretto, 2013).

Canonical case-control designs, which compare group means, are poorly suited to resolving heterogeneity. This framework imposes an artificial homogeneity, assuming two well-defined groups with equal variance irreflective of the true population (Marquand, Rezek, et al., 2016). This assumption is not met in autism and many other neuropsychiatric disorders. Previous work has shown that when clinical subgroups differ in opposite directions, or only a subset deviates, group-level analysis can dilute or obfuscate the effect: this averaging may partly contribute to well-documented inconsistencies in autism research across cohorts (Agelink Van Rentergem et al., 2021; Keown et al., 2013; Lombardo et al., 2019). Rather than considering autism as a diagnostic category or deviation from normal variation, we must identify subgroups characterized by distinct genetic, neural, and clinical profiles (Ross & Margolis, 2019).

Data-driven subtyping is thus essential to characterize autism heterogeneity. Many unsupervised clustering methods struggle with high-dimensional neuroimaging data, where the signal-to-noise ratio is generally lower than clinical metrics and features typically outnumber participants (Marquand, Wolfers, et al., 2016). Similarity Network Fusion (SNF) is a person-centered method that offers a principled solution to this problem (B. Wang et al., 2014). Instead of directly concatenating raw features, SNF constructs participant-similarity networks for each modality and then fuses them through iterative nonlinear message-passing into a final, balanced similarity matrix (B. Wang et al., 2014). Strong local relationships that are consistent across multiple modalities are reinforced while weak relationships are sparsified, yielding a fused network where concordant multimodal participant structure is amplified (B. Wang et al., 2014). SNF has uncovered subgroups within and across psychiatric disorders (Gao et al., 2025; Jacobs et al., 2021; Stefanik et al., 2018; C. Wang et al., 2023), demonstrating its utility for parsing clinical heterogeneity. SNF can accept a pre-specified number of clusters or be fully unsupervised. Thus far, the number of distinguishable subgroups may depend on sample size and the modalities integrated.

Fusing fMRI activation with clinical measures yielded four clusters (Xiao et al., 2022), whereas integrating structural and functional MRI measures from ABIDE yielded two subtypes (Gao et al., 2025). A key question is whether the inferred subgroups persist across hyperparameter configurations and participant subsamples. A data-driven method for assessing the stability of the SNF hyperparameter configurations is necessary to ensure that the resulting solution reflects true structure in the data, rather than model artifact.

Data-driven autism subtyping studies using SNF have typically clustered on one or two modalities, providing a valuable foundation for characterizing unique facets of autism (Gao et al., 2025; Xiao et al., 2022; Zahiri et al., 2024). However, converging evidence indicates that nascent autism heterogeneity manifests from interacting biological scales (Mandelli et al., 2023; Perets et al., 2026; Warrier et al., 2022; Zhou et al., 2022). By integrating complementary information, multimodal subtyping can yield a more comprehensive characterization of autism heterogeneity, capturing dynamic variation that one or two modalities cannot (Cociu et al., 2018). Additionally, co-occurring conditions are the rule rather than the exception in autism. An estimated >70% of autistic individuals have at least one concurrent condition, partially explained by overlapping common-variant genetic liability between these disorders and autism (Grove et al., 2019; Lai et al., 2014; Leblond et al., 2024; Lee et al., 2019). A fuller account of autism heterogeneity must then also span secondary traits and commonly co-occurring psychiatric conditions, including ADHD (28%), anxiety (20%), and depressive disorders (11%) (Lai et al., 2019). Linking neurobiology to psychiatric clinical outcomes grounds phenotypes in neurobiological mechanisms (Libero et al., 2015); for instance, brain-circuit mood disorder subtypes have been shown to predict treatment response (Song et al., 2024). Thus, modeling broader behavioral psychopathology alongside core autism traits could uncover subgroups that core-trait models may miss.

Here, we use data-driven machine learning to parse latent structure in autism heterogeneity. We applied SNF to 116 richly phenotyped youth with autism with an IQ of approximately 70 and above, integrating resting-state functional connectivity, polygenic scores for autism and commonly co-occurring conditions, and clinical measures spanning core autism traits and broader psychopathology. To our knowledge, this is the first autism subtyping study to fuse neuroimaging, genetic, and clinical measures spanning core and co-occurring features in a single data-driven model. We robustly treat SNF configuration as a model-selection problem. The data determined the optimal number of clusters: with *metaSNF*, we identified the most optimal solution by meta-clustering 800 candidate hyperparameter configurations and subsampled to test solution-level and subject-level stability (Caruana et al., 2006; Velayudhan et al., 2026). We characterized subtype separation and then performed external validation with held-out clinical measures. Finally, we compared the clusters to 139 typically-developing (TD) individuals held-out of the model as a baseline normative reference, benchmarking effects against a conventional case-control comparison. We hypothesized that the autism clusters would differ on neural and genetic measures obscured by pooled case-control analyses. By incorporating broader measures of psychopathology associated with autism across multiple modalities, we derive a finer-grained subtyping lens that reveals cluster-specific differences otherwise obfuscated by canonical case-control design.

## Methods

### Participant Selection and Demographics

Children and adolescents were recruited across four sites (Harvard University, University of California, Los Angeles (UCLA), University of Washington / Seattle Children’s Research Institute, and Yale University) for the Autism Center of Excellence (ACE) Network as part of the Gender Exploration of Neurogenetics and Development to Advance Autism Research (GENDAAR; NIMH100028) Consortium, and the UCLA ACE Center study. Exclusion criteria for both autism and TD groups included any known syndromic condition, history of other neurological disorders, premature birth, and an inability to comprehend scan instructions. This sample does not include autistic individuals with intellectual disability. To maintain independent data points, only one individual was randomly retained per sibling pair. All autistic participants were required to have a clinical diagnosis of autism, confirmed using the Autism Diagnostic Observation Schedule (ADOS-G; Lord et al., 2000), its second edition (ADOS-2; Lord et al., 2012), or the Autism Diagnostic Interview-Revised (ADI-R; Lord et al., 1994). TD controls were required to have no first- or second- degree relatives diagnosed with autism, no evidence of elevated autism traits as measured by the Social Responsiveness Scale, Second Edition (SRS-2; <u>Constantino &</u> <u>Gruber, 2012)</u>, and no known psychiatric or developmental disorders. In addition to exclusion criteria based on standard quality control procedures, autism participants were excluded if they did not have complete data across all modalities due to the mathematical requirements of SNF. The modality and measure specific number of participants is available in **Supplementary Material 1**. The final sample included 116 autism and 139 TD participants (N=255, 100 female, 7.75-17.99 years). Anonymized data are publicly available through the National Institute of Mental Health Data Archive.

Demographic information of the final sample is presented in **Table 1**. Descriptive statistical comparisons were conducted in R by testing for normality with Shapiro-Wilk and applying the appropriate Welch’s t-test, chi-squared test, or non-parametric equivalent. Autism and TD groups did not differ on sex, age, site/scanner, or motion during MRI (all *p*s>0.05), but, as expected, significantly differed on Full-Scale IQ (FSIQ, *p*=2.23 × 10^-8^), such that the autism group exhibited significantly lower FSIQ scores than the TD group.

**Table 1.**
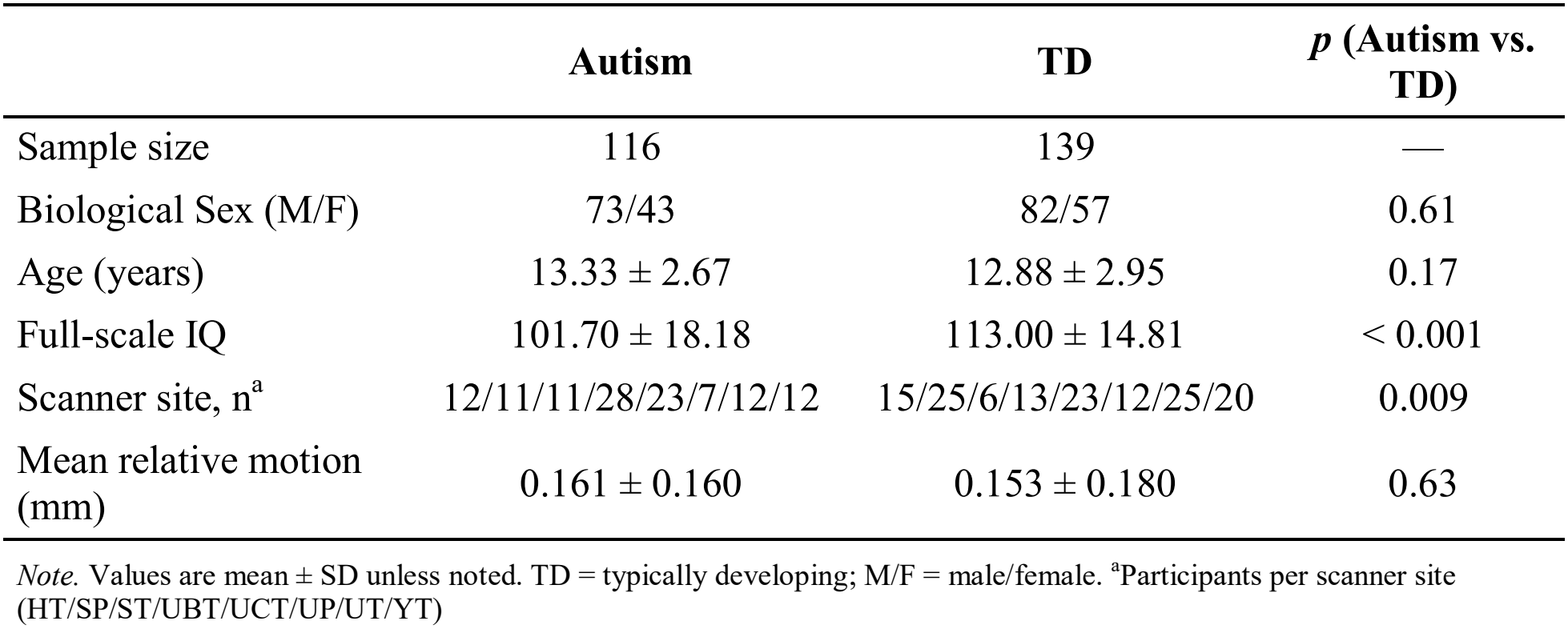
Sample Descriptives.

|  | **Autism** | **TD** | ***p* (Autism vs. TD)** |
|---|---|---|---|
| Sample size | 116 | 139 | — |
| Biological Sex (M/F) | 73/43 | 82/57 | 0.61 |
| Age (years) | 13.33 ± 2.67 | 12.88 ± 2.95 | 0.17 |
| Full-scale IQ | 101.70 ± 18.18 | 113.00 ± 14.81 | < 0.001 |
| Scanner site, n<sup>a</sup> | 12/11/11/28/23/7/12/12 | 15/25/6/13/23/12/25/20 | 0.009 |
| Mean relative motion (mm) | 0.161 ± 0.160 | 0.153 ± 0.180 | 0.63 |

*Note.* Values are mean ± SD unless noted. TD = typically developing; M/F = male/female. <sup>a</sup>Participants per scanner site (HT/SP/ST/UBT/UCT/UP/UT/YT)

### Data Acquisition and Processing Resting-State Functional MRI

Resting-state functional magnetic resonance imaging (rsfMRI) scans were acquired with a Siemens 3T Trio scanner using a 12-channel head coil, or a Siemens 3T Prisma scanner using a 20-channel head coil. rsfMRI scans were acquired and preprocessed as previously described in Lawrence et al., 2020, and detailed in **Supplementary Material 2**. Briefly, we preprocessed with FMRIB’s Software Library and AFNI (Cox, 1996; Esteban et al., 2019), removed single-subject motion confounds with Independent Component Analysis Automatic Removal of Motion Artifacts (Pruim et al., 2015), and included mean cerebrospinal fluid time series, mean white matter time series, and mean global time series and their temporal derivatives as nuisance regressors (Power et al., 2014).

Three neurocognitive circuits have been strongly implicated in autism: the Salience (SN), Default Mode (DMN), and Central Executive (CEN) Networks (V. Menon, 2011; Uddin et al., 2015; Green et al., 2016; Ilioska et al., 2023; Lawrence et al., 2019; Uddin & Menon, 2009). The SN modulates the self-referential activity of the DMN and executive functioning role of the CEN by detecting and responding to interoceptive and environmental stimuli (B. Menon, 2019; V. Menon & Uddin, 2010; Padmanabhan et al., 2017). However, the direction of these differences is inconsistent across studies, which may be driven by varying sample ages, limited sample size, and heterogeneity within autism functional connectivity. This motivated us to include triple-network nodes in the SNF model to test whether connectivity differences are subgroup-specific.

To evaluate triple-network architectures, we used an ROI-based method to calculate pairwise functional connectivity between and within networks for a total of 36 rsfMRI features. Mean time series for key *a priori* nodes in the SN, DMN, and CEN were extracted from 5-mm radius spherical seeds previously used to study functional connectivity in autism (Lawrence et al., 2020; Uddin et al., 2011, 2015). SN nodes comprised the bilateral frontoinsular cortex (L/R FIC) and anterior cingulate cortex (ACC). DMN nodes were located in the posterior cingulate cortex (PCC) and ventromedial prefrontal cortex (vmPFC). CEN nodes included the bilateral dorsolateral prefrontal cortex (L/R dlPFC) and bilateral posterior parietal cortex (L/R PPC). MNI coordinates are detailed in **Supplementary Material 3**. Finally, we residualized each pairwise connectivity for site/scanner with a linear regression and converted into Fisher’s r-to-z as inputs for the SNF model.

### Genotyping and Polygenic Scores

Participant DNA was extracted from saliva or whole-blood samples using standard protocols from the Gentra Puregene Blood DNA extraction kit (Qiagen) or the OraGene Collection Kit (DNA GenoTek). According to standard manufacturer protocols, genome-wide single nucleotide polymorphism (SNP) data were extracted at Yale University or the UCLA Neuroscience Genomics Core using Illumina Omni-1, Omni2.5 (versions 1.2-1.4) exome platforms (Illumina Inc.). Quality control of genetics data was performed in PLINK v1.90 (Purcell et al., 2007) on SNPs common across all batches. We then performed quality control on the final merged plink filebatch by removing SNPs and individuals with missingness >0.02, checked for inferred sex mismatches, Hardy Weinberg Equilibrium *P*>1e-10, minor allele frequency (MAF) <0.01, and heterozygosity rate deviating more than 3 standard deviations from the mean. Genotypes that passed quality control were subsequently processed using McCarthy Group tools to align formatting prior to submission to the Trans-Omics for Precision Medicine (TOPMed) imputation server, using the TOPMed r3 reference panel in GRCh37/hg19 (Das et al., 2016; Fuchsberger et al., 2015; Taliun et al., 2021). Post-imputation QC included filtering for high imputation quality (INFO >0.8) and MAF > 0.05 (Trubetskoy et al., 2022).

To calculate ancestry, we performed additional quality control on the imputed genotypes, filtering for missingness >0.01 and performed two iterations of pruning for linkage disequilibrium (r^2^<0.2, 200 SNP windows) (Trubetskoy et al., 2022). After removing related individuals, genetic ancestry was assigned by merging genotype data with reference panels from the 1000 Genomes Project (The 1000 Genomes Project Consortium et al., 2015) and applying a k-nearest neighbors clustering algorithm on the first five genetic principal components. The full genetics sample comprised 356 youth, grouped by genetic ancestry: 216 European (EUR), 92 admixed American (AMR), 27 African (AFR), 20 East Asian (EAS) and 1 South Asian (SAS). The singular SAS subject was omitted from subsequent analyses due to the group’s small sample size, which precluded this ancestry from being accurately modeled using PCA.

Because our sample spans multiple ancestries, we computed PGS scores across all ancestries with PRS-CSx (Ruan et al., 2022). PRS-CSx improves polygenic score prediction by jointly modeling multi-ancestry GWAS summary statistics to estimate population-specific SNP effect sizes. For GWAS without multi-ancestry summary statistics, we used the *–meta* flag to calculate population-specific posterior effect size estimates with an inverse-variance-weighted meta-analysis (Ge et al., 2022). After computing multi-ancestry effect sizes, PRSice was used to compute PGS scores for a range of GWAS *P*-value thresholds (Euesden et al., 2015)

The genetics sample was subsetted to 255 subjects with complete rsfMRI and clinical data prior to generating PGS. Our final sample (N=255) included 154 EUR (74 autism, 80 TD), 64 AMR (31 autism, 33 TD), 16 AFR (5 autism, 11 TD) and 15 EAS (6 autism, 9 TD). A total of 6 PGS scores were computed for each subject based on GWAS summary statistics from the largest studies available to date, including multi-ancestry GWAS where possible. PGS were calculated for ADHD, Anxiety, Autism, Major Depressive Disorder (MDD), Schizophrenia, and Sleep Chronotype (Adams et al., 2025; Grove et al., 2019; Jones et al., 2019; Meng et al., 2024; Strom et al., 2026; Trubetskoy et al., 2022; Van Der Laan et al., 2025). Effective sample sizes and detailed GWAS information are provided in **Supplementary Material 4**. We residualized each PGS for the first five ancestry principal components and genotyping batch to account for residual population structure and technical variation. Finally, we z-scored each residualized PGS prior to input into the SNF model.

### Input Clinical Measures

We selected four widely-used and well-validated, parent-reported questionnaire measures assessing core autism symptomatology and other key behavioral domains commonly affected in autism. For each measure, total and composite t-scores were evaluated post-hoc to summarize cluster profiles. Higher scores on each input clinical measure are indicative of greater functional impairment.

The Social Responsiveness Scale (SRS; Constantino & Gruber, 2012) input features included the five subscale t-scores (Social Awareness, Social Cognition, Social Communication, Social Motivation, Restricted/Repetitive Behavior). Breadth of repetitive behaviors was assessed with the Repetitive Behavior Scale (RBS-R; Bodfish et al., 2000). We included six weighted RBS-R scores (Compulsive Behavior, Restricted Interests, Ritualistic Behavior, Sameness Behavior, Self-Injurious Behavior, Stereotypic Behavior). To measure overall psychopathology, we used parent responses on the Child Behavior Checklist (CBCL; Achenbach & Rescorla, 2001). Our input CBCL features consisted of t-scores from the 8 syndrome scales (Anxious/Depressed, Withdrawn/Depressed, Somatic Complaints, Social Problems, Thought Problems, Attention Problems, Aggressive Behavior, Rule-Breaking Behavior). Lastly, executive functioning was assessed using the parent-report Behavior Rating of Executive Function (BRIEF; Gioia et al., 2000), and our input BRIEF features consisted of eight t-scores (Inhibit, Shift, Emotional Control, Initiate, Working Memory, Plan/Organize, Organization of Materials, Task Monitor). The SRS Total t-score, RBS-R Total weighted score, CBCL Total t-score, and BRIEF composite scores (Behavioral Regulation Index, Metacognition Index, Global Executive Composite Index) were held-out for post-hoc cluster characterization. We residualized each clinical measure for site, and to ensure robust comparability across assessments, we standardized all input and held-out measures into z-scores.

### Held-Out Clinical Measures

To validate that our data-driven cluster labels capture distinct, clinically meaningful phenotypes, we leveraged held-out gold-standard autism assessments. Autism diagnostic history was assessed using the parent-report ADI-R (Lord et al., 1994). Features consisted of the overall algorithm historical domain scores: Reciprocal Social Interaction, Communication, and Restricted/Repetitive Behaviors. Clinician-observed autism traits were measured using the ADOS-2 (Lord et al., 2012), including the Social Affect, Restricted and Repetitive Behavior, Calibrated Severity, and Total Scores. Social-communication was screened using the parent-report Social Communication Questionnaire (SCQ) Total Score (Rutter et al., 2003). Lastly, adaptive functioning was assessed with the Vineland Adaptive Behavior Scales core domain standard scores (Communication, Daily Living Skills, Socialization) and overall Adaptive Behavior Composite score (Sparrow et al., 2016). We residualized for site and then standardized all held-out clinical measures into z-scores. External clinical measures not used as SNF inputs were available for subsets of participants: ADI-R (N=116), ADOS-2 (N=101), SCQ (N=64), and Vineland (N=64). Detailed information on all clinical instruments are available in **Supplementary Material 5**.

### Similarity Network Fusion

SNF is a mathematical algorithm that effectively integrates high-dimensional, multimodal data by constructing similarity matrices for each modality and iteratively fusing them with message passing theory until they converge into a final affinity matrix (B. Wang et al., 2014). All features were robustly standardized prior to input into SNF, which builds participant similarity networks highly sensitive to differences in feature scale. *z*-scored features are transformed into modality-specific similarity matrices with a scaled exponential kernel (**Figure 2A**), which are subsequently normalized and filtered into global and local views of inter-subject relationships (**Figure 2B**). Each modality passes information to each other through the global and local views, until the final affinity matrix is a balanced integration of signals across all modalities, preserving complementary network structure yet also prioritizing strong pairwise similarities by applying a sparsity term to remote connections (**Figure 2C**). Spectral clustering then partitions the final affinity matrix.

**Figure 1.**
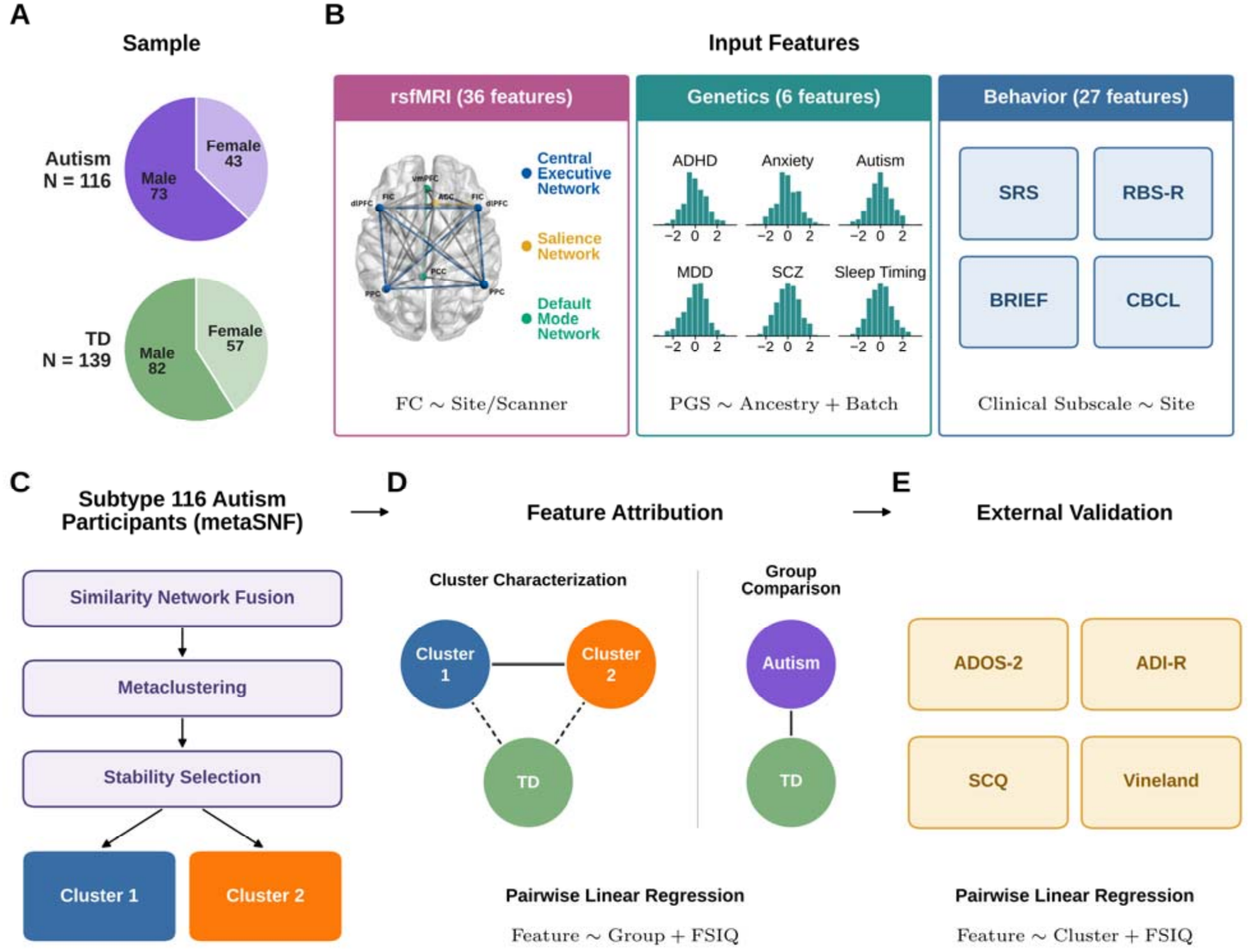
Study Design. We derived data-driven subtypes from neuroimaging, genetic, and clinical data using similarity network fusion (SNF) with model selection. (A) Sample sizes and sex distribution for the autism and typically developing (TD) groups. (B) Input features for SNF by modality: 36 rsfMRI functional connectivity (FC) metrics of the Central Executive, Salience, and Default Mode Networks; six polygenic scores (PGS; ADHD, Anxiety, Autism, MDD, SCZ, Sleep Timing); and 27 clinical subscales. (C) 116 autism participants were subtyped: different SNF hyperparameter configurations were hierarchically clustered to select representative solutions with *metaSNF*, and the optimal solution was chosen by subsampling stability (detailed in Figure 2). (D) Final clusters were characterized by comparing differences on SNF input features (solid line) and benchmarking them against a typically developing baseline (dashed lines). We performed a conventional case-control analysis by collapsing across clusters to compare autism vs. TD. (E) Clusters were externally validated on held-out clinical measures.

**Figure 2.**
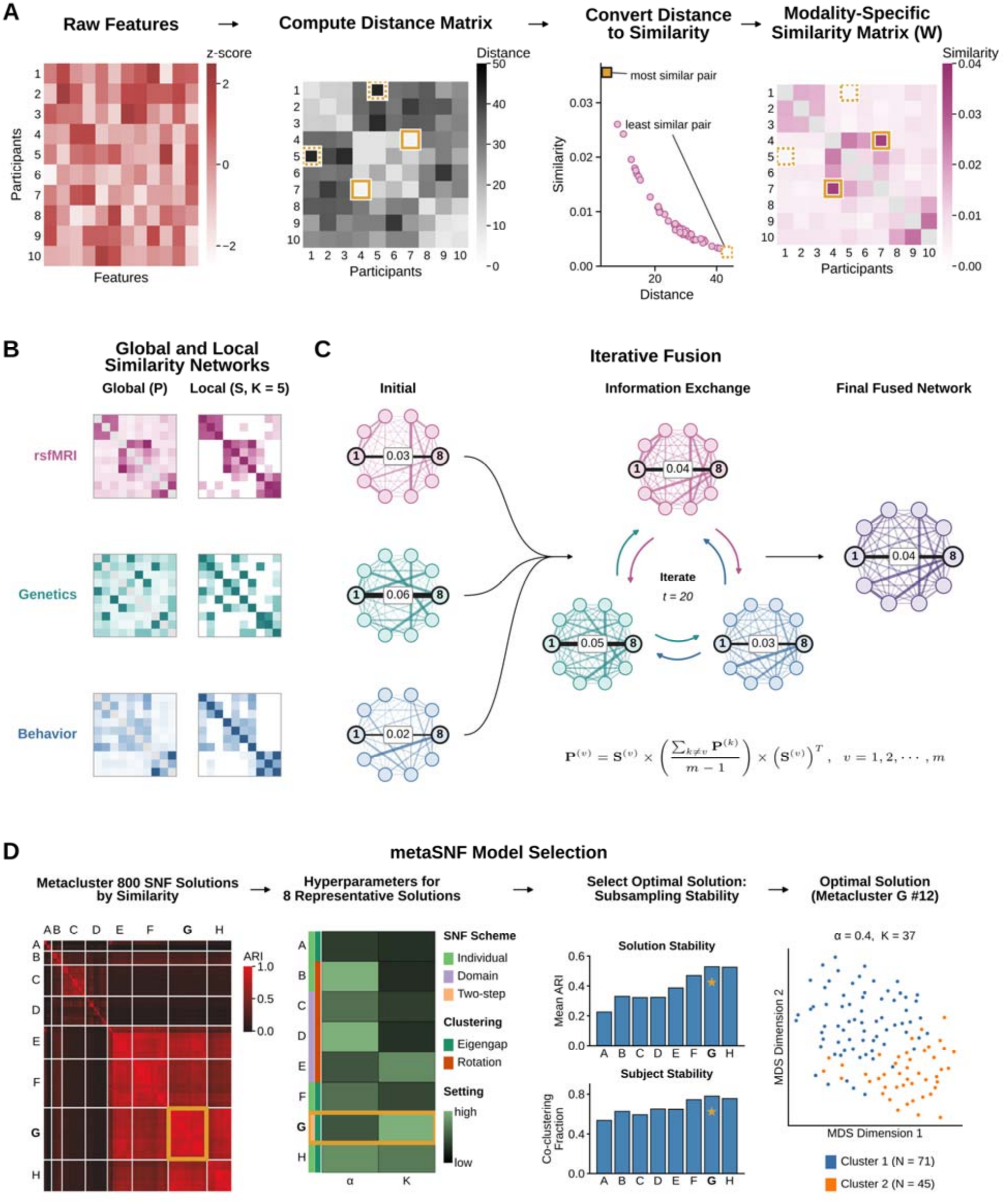
Similarity Network Fusion. (A) Pairwise squared Euclidean distances are calculated between participants’ *z*-scored features to form a distance matrix. Distances are converted to similarities with a scaled exponential kernel. Closer pairs have higher similarity in the modality-specific similarity matrix *W*. Solid gold boxes mark the most similar pair, and dashed gold boxes mark the least similar pair. (B) Each modality’s similarity matrix is normalized into a global *P*-matrix, modeling every pairwise relationship, and a local *S*-matrix, retaining only each participant’s *k*-nearest neighbors. (C) The bold edge and its value track one simulated example pair (participants 1 and 8). Across 20 iterations, each modality’s network is updated from its own *S*-matrix and the average of the other modalities’ *P*-matrices until convergence. The final fused network is the balanced average of the updated modality networks. (D) 800 SNF configurations were hierarchically clustered with the adjusted Rand index (ARI) into eight metaclusters (A–H). The solution with the highest ARI per metacluster was selected as its representative solution. The heatmap shows the hyperparameters of the eight representative solutions (**Supplementary Material 6**). The solution with the highest solution stability and subject stability across 100 subsamples was selected (solution #12 from metacluster G), yielding two clusters.

Rather than selecting default parameters, we performed robust model selection by leveraging *metaSNF* (Caruana et al., 2006; Velayudhan et al., 2026). This R package systematically samples SNF hyperparameter configurations, spanning multiple clustering algorithms, distance metrics, weighting matrices, fusion schemes, hyperparameters, and feature subset/component dropouts to test for noise-to-feature-signal ratio (**Supplementary Material 6**). Each configuration generates a SNF affinity matrix, which is then partitioned using spectral clustering to derive individual cluster assignments. *metaSNF* calculates pairwise Adjusted Rand Index (ARI) for each solution, and hierarchically metaclusters them. The solution with the highest ARI was selected as the representative solution from each metacluster, substantially reducing the candidate set of solutions to make model selection more tractable. To select the top clustering solution, we subsampled 80% of the full participant pool randomly 100 times per representative solution to test solution-level and subject-level stability. We computed pairwise ARIs between each of the 100 SNF runs to quantify how similar cluster solutions are across subsamples regardless of the participants included. To examine subject-stability at a more granular scale, the coclustering fraction computes how often pairs of subjects are co-assigned to the same cluster as the original run across all subsamples.

### Statistical Analyses

After selecting the optimal solution, we tested for differences between the identified autism clusters by fitting linear regression models for each SNF input feature, covarying for FSIQ in line with previous work and applying FDR correction to control for multiple comparisons (Benjamini & Hochberg, 1995). This downstream feature identification was strictly for descriptive characterization and domain attribution rather than predictive cluster validation. We applied the same regression model in all subsequent tests. In follow-up analyses, we benchmarked cluster differences with typical development by performing two pairwise linear regression tests for features demonstrating significant differences between clusters: Cluster 1 vs TD, and Cluster 2 vs TD. We applied FDR correction across the combined comparison matrix, establishing a stricter significant threshold than evaluating each contrast independently. To validate that SNF clustering uncovered latent neurobiological heterogeneity that would have been obscured by a prototypical case-control analysis, we merged autism participants into a single group and compared them to TD controls on significant cluster-discriminating features using linear regression models, again covarying for FSIQ. Finally, to validate our subtypes and evaluate phenotypic generalization, we fit linear regression models to test whether cluster assignments differentiated on clinical measures held-out from the original SNF model.

In exploratory post-hoc analyses, we tested whether the association between MDD PGS and CBCL depression-related indices (Anxious/Depressed and Withdrawn/Depressed) differed by cluster to characterize autism heterogeneity across scales. For each measure, we fit a linear regression with CBCL score as the outcome and tested the cluster × MDD PGS interaction, correcting for multiple comparisons with FDR. We then computed Pearson’s correlations between MDD PGS and each scale within each cluster. For comparison with a pooled approach, we also computed these Pearson’s correlations across the whole autism sample.

## Results

The SNF model included 69 features from 116 autistic participants, spanning triple-network functional connectivity, polygenic scores, and clinical behavioral measures. With *metaSNF*, we sampled 800 possible hyperparameter combinations and hierarchically metaclustered their pairwise ARI to form 8 metaclusters (A-H, **Figure 2D**). We selected one representative solution with the highest ARI from each metacluster, yielding eight representative solutions for stability testing. The hyperparameter configurations for the eight representative solutions are shown in **Figure 2D**.

The representative solution from Metacluster G had both the highest solution-level agreement (mean ARI=0.53) and the highest subject-level stability (mean co-clustering fraction=0.78) from the representative solutions. Consistent with this, the subject-level stability density for this solution was rightward skewed (**Supplementary Figure 1**), indicating that participants were typically assigned to the same cluster as in the original solution across subsamples. The top solution produced a 2-cluster structure (hyperparameters =0.4, k=37, t=20, and spectral clustering with eigen-gap heuristic) sorting 116 autistic participants into Cluster 1 (N=71) and Cluster 2 (N=45). There were no significant differences in motion and demographic characteristics between clusters (**Table 2**, all *p*s>0.05). Thus, acquisition and demographic differences are unlikely to explain the cluster structure.

**Table 2.**
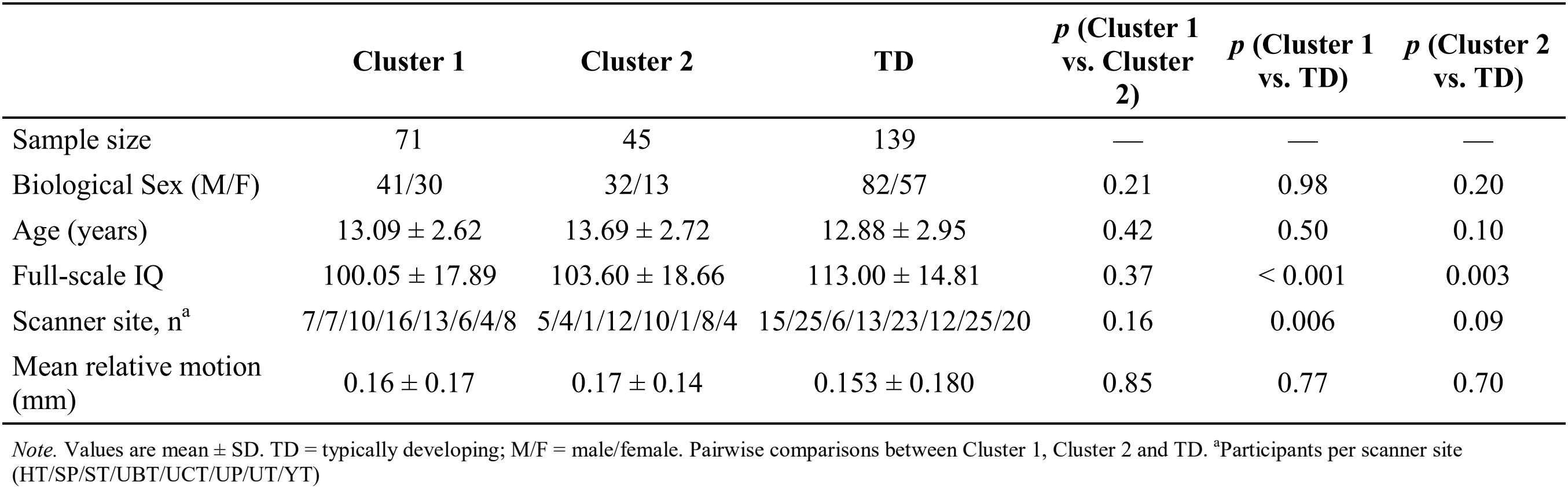
Cluster Descriptive Statistics.

Neither cluster differed significantly from the TD group in motion, age, and sex (all *p*s>0.05). However, as expected, both autism clusters exhibited significantly lower FSIQ compared to the TD group (*p*<0.01). Additionally, while site/scanner distributions did not differ between the two autism clusters (*p*=0.16), Cluster 1 differed significantly from the TD group in site/scanner composition (*p*=0.006). Complete cluster demographics are included in **Table 2**.

Of the 69 original input features, 30 features were significantly different between Cluster 1 and 2: three rsfMRI pairwise connections, one polygenic score, and nearly all clinical measures (except for RBS-R Self-Injurious Behaviors). We then evaluated differences between each cluster and the TD group on these 30 significant features as a normative baseline. Because clusters were derived from these features, these results are descriptive and are not interpreted as tests of cluster validity.

Three SN and CEN functional connections differed between the two clusters: SN anterior cingulate cortex (ACC) with CEN right posterior parietal cortex (PPC), CEN left PPC, and CEN right dorsolateral prefrontal cortex (rdlPFC) (**Figure 3A**). Cluster 1 showed higher connectivity than Cluster 2 on all three pairs (right PPC: β=0.23, *q*=0.004; right dlPFC: β=0.21, *q*=0.034; left PPC: β=0.18, *q*=0.033), and also higher connectivity on all three pairs compared to TD (right PPC: β=0.13, *q*=0.033; right dlPFC: β=0.11, *q*=0.017; left PPC: β=0.10, *q*=0.017). Cluster 2 did not differ from TD on any pair (all *q*≥0.16; β from −0.10 to -0.06). Of the six polygenic scores, MDD PGS significantly differed between clusters (**Figure 3B**). Cluster 1 had a significantly elevated MDD PGS compared to Cluster 2 (β=0.62, *q*=0.001). Compared to the TD group, Cluster 1 expressed a significantly higher common genetic liability for MDD (β=0.64 SD, *q*<0.001), whereas Cluster 2 did not differ from TD (β=0.03 SD, *q*=0.86). Clusters differed significantly on 26 of the 27 input behavioral measures, except for RBS-R Self-Injurious Behaviors (**Figure 4**).

**Figure 3.**
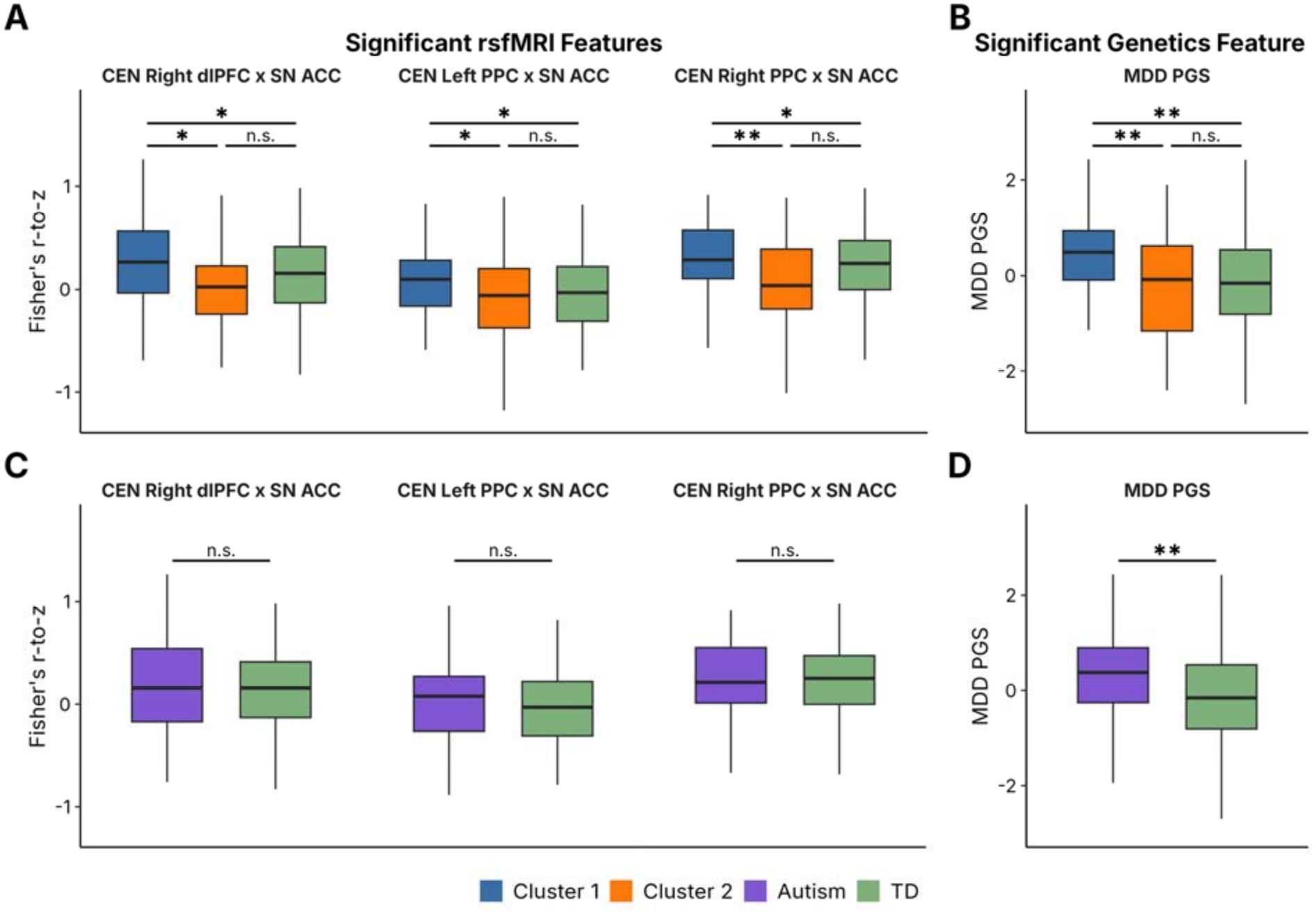
Neurobiological Characterization of the Autism Subtypes. (A, B) Boxplots show the four neurobiological features that differed significantly between clusters. (C, D) When the autism clusters were combined into a single group, no functional connectivity differences were observed between the pooled autism group and the TD group (C), whereas MDD PGS was higher in the autism group than in the TD group (D). All features were tested with pairwise linear regression with FSIQ as a covariate, FDR corrected. * *q*<.05, ** *q*<.01; n.s., not significant.

**Figure 4.**
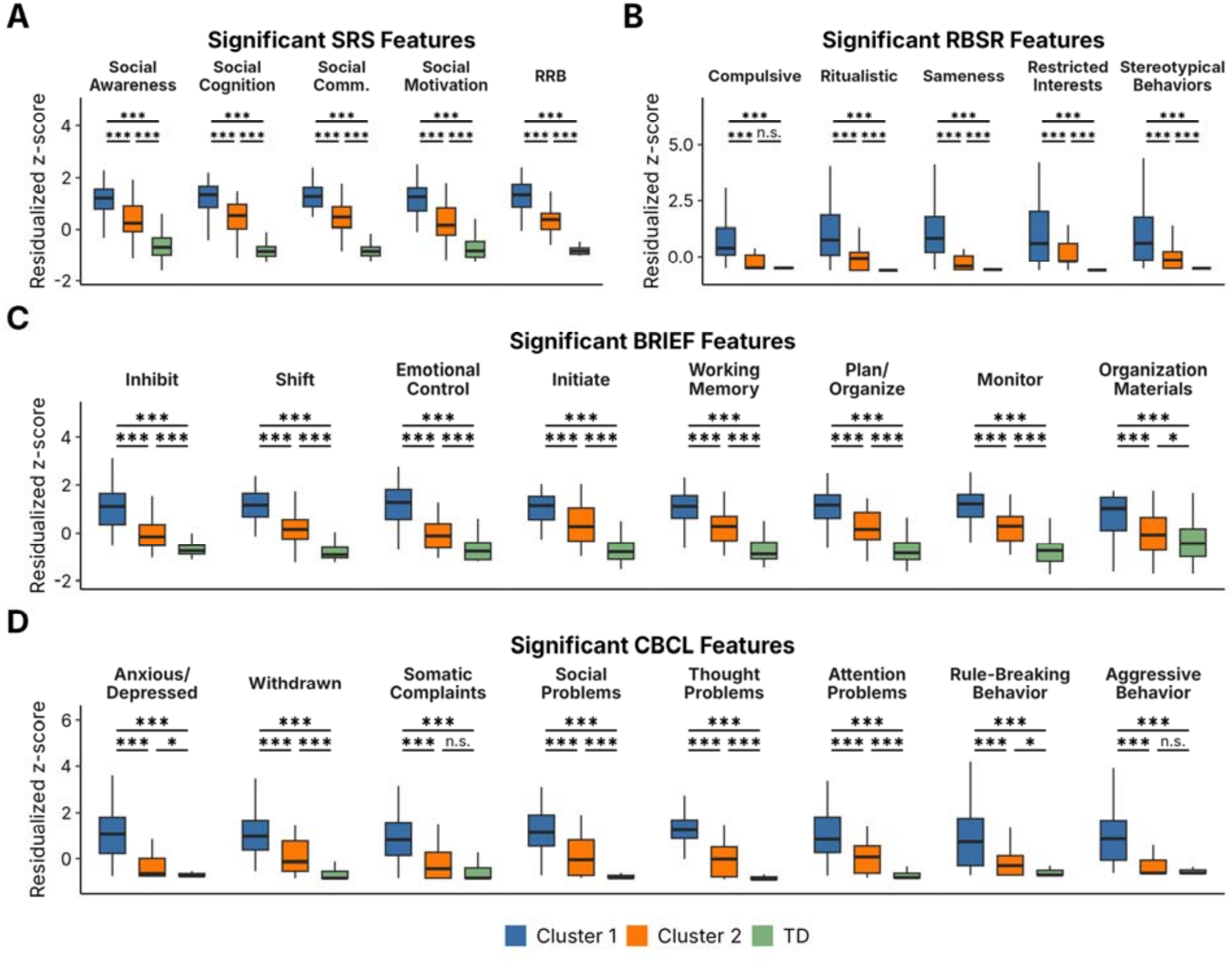
Behavioral Characterization of the Autism Subtypes Across Clinical Subscales. Boxplots show clusters were significantly different on 26 out of 27 input behavioral features. Subtypes differed on core autism traits captured by (A) SRS and (B) RBS-R (except for Self-Injurious Behaviors) and broader psychopathology characterized by (C) BRIEF and (D) CBCL. Higher scores indicate greater impairment. Cluster 1 exhibits systematically higher scores than Cluster 2, and is also significantly higher than the TD group. Cluster 2 consistently exhibits a milder profile than Cluster 1, but is still more impacted than TD on 23 of 26 features; Cluster 2 did not differ from TD on RBS-R Compulsive, CBCL Somatic Complaints, and CBCL Aggressive Behavior subscales. * *q*<.05, *** *q*<.001; n.s. not significant.

Cluster 1 systematically scored higher than Cluster 2 on every identified measure (all *q*<0.001, β from 0.70 to 1.33), a profile characterized by more impacted behavior across input domains. Cluster 1 showed higher core autism symptoms on all five SRS subscales (Social Awareness, Social Cognition, Social Communication, Social Motivation, Restricted/Repetitive Behavior) and more repetitive behavior on five RBS-R subscales (Compulsive Behavior, Ritualistic Behavior, Sameness Behavior, Stereotypic Behavior, Restricted Interests). Cluster 1 also showed poorer executive function on all eight BRIEF scales (Inhibit, Shift, Emotional Control, Initiate, Working Memory, Plan/Organize, Organization of Materials, Task Monitor) and higher co-occurring psychiatric symptoms on all eight CBCL syndrome scales (Anxious/Depressed, Withdrawn/Depressed, Somatic Complaints, Social Problems, Thought Problems, Attention Problems, Rule-Breaking Behavior, Aggressive Behavior). Pairwise comparisons confirmed that both autism clusters differed significantly from the TD group (Cluster 1: *q*<0.001, β from 1.17 to 1.95; Cluster 2: *q*<0.05, β from 0.22 to 1.16) on nearly all of these measures in a clear stepwise pattern (Cluster 1 > Cluster 2 > TD). Cluster 2 did not differ from TD on RBS-R Compulsive Behaviors (*q*=0.14), CBCL Aggressive Behavior (*q*=0.08) or Somatic Complaints (*q*=0.353). Post-hoc summary scores (SRS Total, RBS-R Total, CBCL Total Problems, and BRIEF Behavioral Regulation Index, Metacognition Index, and Global Executive Composite) recapitulated the same stepwise pattern (**Supplementary Figure 2**).

To assess external validity, we tested clusters on four clinical instruments withheld from the SNF model: ADOS, ADI-R, SCQ, and Vineland. On the ADI-R, Cluster 1 had a significantly higher Repetitive Behavior Score than Cluster 2 (β=0.95, *q*=5.35 × 10^-6^) whereas the Social and Verbal Communication domains did not differ (**Figure 5**). On the Vineland, Cluster 1 showed more impacted adaptive functioning in the Socialization Domain, trending after correction (**Figure 5**, β=-0.58, *p*=0.017, *q*=0.069). Vineland Communication, Daily Living Skills and the Adaptive Behavior Composite did not significantly differ. Additionally, clusters did not differ on the ADOS or SCQ.

**Figure 5.**
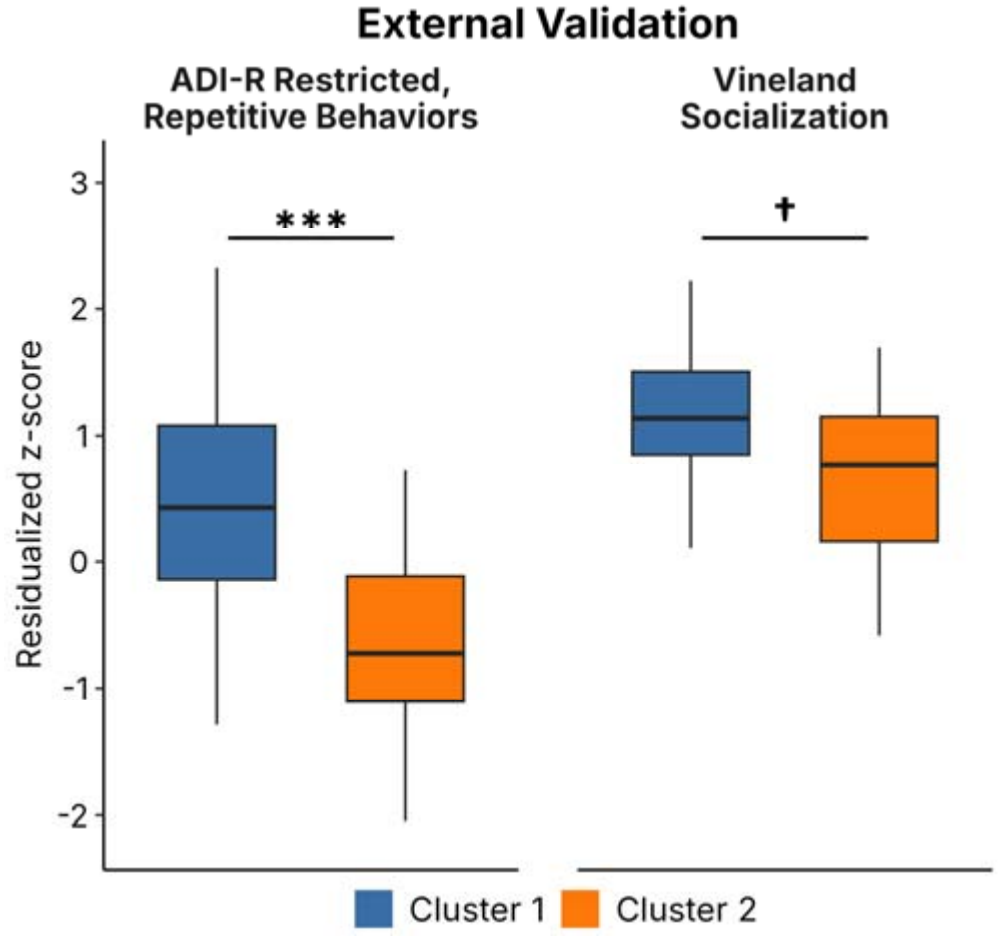
External Validation of the Autism Subtypes on Held-Out Clinical Measures. Boxplots compare Cluster 1 and Cluster 2 on clinical measures that were held out from SNF. Vineland scores are reverse-scored so that higher values indicate greater impairment. *** *q*<.001; † *p*<.05 uncorrected (*q*=.069).

To benchmark our cluster-based approach against a conventional case-control framework, we combined all autistic participants and compared them to TD (autism vs. TD) on the 30 features that differed between autism clusters, using the same covariates as the cluster analyses. There were no group differences in any CEN-SN functional connectivity (*q*>0.05, βs:0.033-0.048) (**Figure 3C**). MDD PGS was higher in the autism group than in TD (**Figure 3D**, *q*=0.003, β=0.40). Diagnostic group differences followed the expected clinical pattern (all *q*<0.001, βs:0.75-1.61), with the autism group scoring significantly higher than TD across all significant behavioral measures on the SRS, RBS-R, BRIEF, and CBCL. This confirms that phenotypic characterization in our sample aligns with established diagnostic distinctions (**Supplementary Figure 3**).

While our case-control analyses show that the pooled autism group has a significantly elevated MDD PGS compared to the TD group, our more granular cluster analyses revealed this difference was driven only by Cluster 1. Accordingly, in exploratory post-hoc analyses, we examined whether this genetic heterogeneity would differentially relate to behavioral heterogeneity in the two autism clusters. We tested whether the association between MDD PGS and CBCL depression-related scales differed by cluster (**Figure 6**). The cluster × MDD PGS interaction predicting the CBCL Anxious/Depressed scale was nominally significant, trending after correction (*p*=0.035, *q*=0.07). Follow-up correlations indicated that this interaction was driven by a significant positive association between MDD PGS and CBCL Anxious/Depressed scale in Cluster 1 (r=0.26, *p*=0.03) and no association in Cluster 2 (r=-0.05, *p*=0.75). Across the whole autism group, MDD PGS was significantly correlated with the CBCL Anxious/Depressed scale only (r=0.29, *p*=0.001, *q*=0.009). The significant pooled association thus appears to be driven by Cluster 1’s higher MDD PGS and Anxious/Depressed scores, suggesting that analyzing the autism group as a whole may obscure subtype-specific effects.

**Figure 6.**
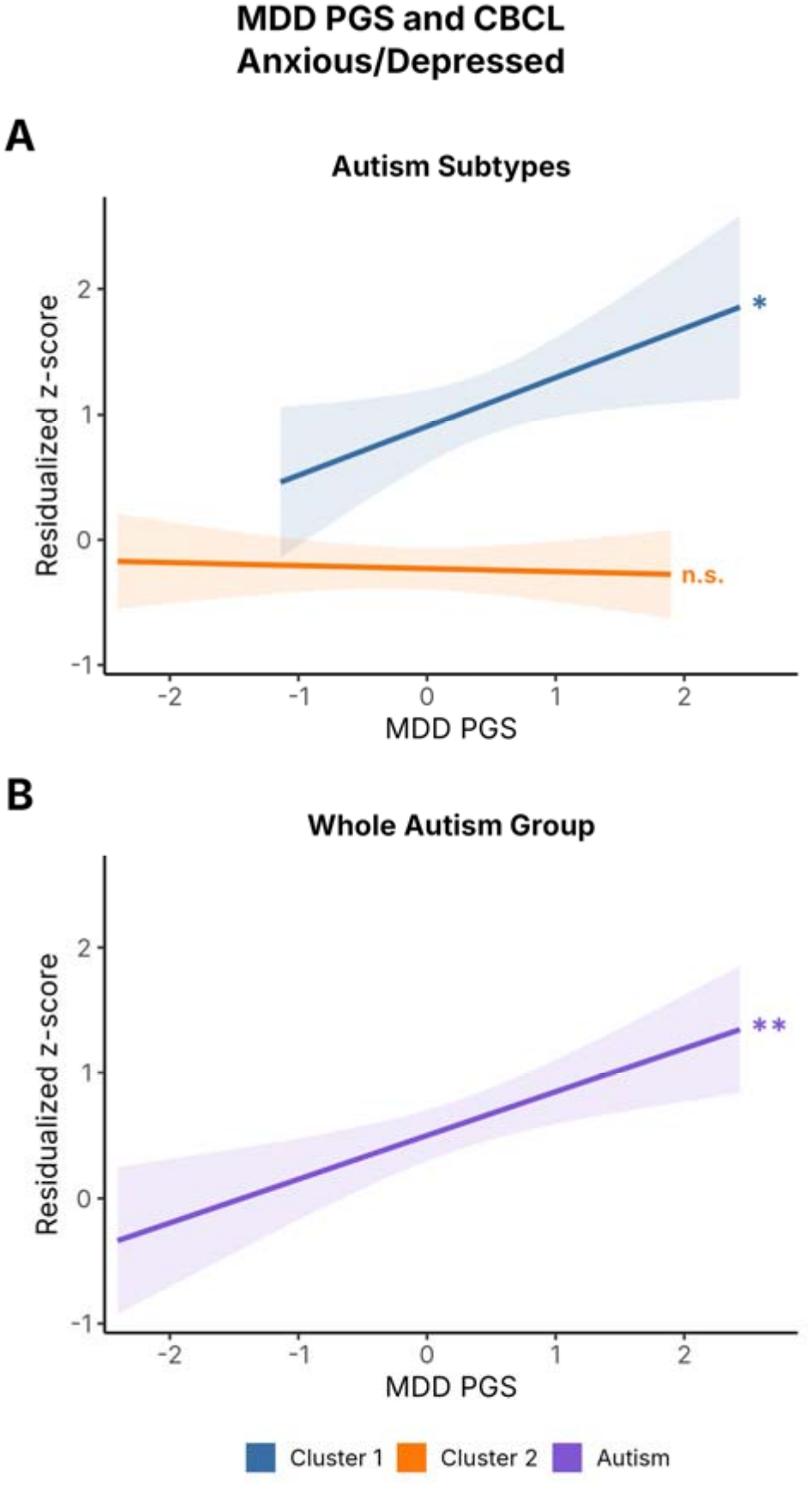
MDD PGS and CBCL Anxious/Depressed Scores. Exploratory post hoc analyses tested whether the association between MDD PGS and co-occurring internalizing symptoms differed between autism subtypes. (A) The cluster × MDD PGS interaction was nominally significant (*p*=0.035, *q*=0.07). In follow-up analyses, the MDD PGS and CBCL Anxious/Depressed association was positive in Cluster 1 (r=0.26, *p*=0.03, *q*=0.08) and absent in Cluster 2 (r=-0.05, *p*=0.75). (B) Across the whole autism group, MDD PGS was positively associated with CBCL Anxious/Depressed scores (r=0.29, *q*=0.009). ** *q*<0.01; † *p*<0.05 uncorrected (not significant after FDR correction); n.s. not significant.

## Discussion

Autism is characterized by profound heterogeneity across biological scales and phenotypic profiles, which hinders diagnosis and the identification of underlying neurobiological mechanisms. To address this challenge, we used SNF to integrate resting-state functional connectivity, polygenic scores, and parent-reported clinical behavior, selecting the most stable clustering solution through *metaSNF* subsampling.

The optimal solution yielded two subgroups with meaningful behavioral profiles encompassing parent-reported core autism traits, executive function, and comorbid psychopathology that was not explained by FSIQ or any other demographic variables. External validation supported that the clusters did not simply track a global behavioral severity gradient. Cluster 1 mapped onto higher ADI-R Repetitive Behavior Scores and nominally lower Vineland Socialization domain scores for the subset of participants with this measure, whereas ADOS-2, SCQ, and the remaining Vineland domains did not differ.

This behavioral split was accompanied by cluster-specific neurobiological findings, showing higher CEN and SN connectivity and higher MDD polygenic liability in Cluster 1. Cluster 1 had higher connectivity between CEN nodes (right dlPFC and left and right PPC) with the SN ACC than both Cluster 2 and TD, whereas Cluster 2 did not differ from TD. Notably, there were no significant differences in the pooled autism-TD comparisons. The neuroimaging pattern is consistent with dilution: averaging a difference in Cluster 1 with no difference in Cluster 2 yields a null in the case-control framework. This may help explain why the direction of triple-network connectivity differences in autism is inconsistent across studies, with reports of both over- and underconnectivity (Abbott et al., 2016; Green et al., 2016; Ilioska et al., 2023; Lawrence et al., 2019; Padmanabhan et al., 2017; Uddin et al., 2015; Uddin & Menon, 2009). The Salience Network is deemed to coordinate activity between the Default Mode and Central Executive

Networks (V. Menon, 2011), so heightened SN-CEN coupling in the more impacted cluster points to altered network integration specific to a subgroup of autistic individuals in our sample. In parallel, MDD polygenic score was significantly higher in the autism group overall, but this pooled difference was driven by Cluster 1 as Cluster 2 did not differ from TD. For rsfMRI, the clusters revealed an effect that the pooled comparison obscured, while the MDD PGS showed that the pooled effect was driven in one distinct subgroup. Together, these results support our hypothesis that clustering provides a more granular account of autism heterogeneity that case-control comparisons cannot.

Our results offer a new perspective on autism heterogeneity: variation among autistic individuals is also structured by co-occurring psychopathology and cross-disorder genetic liability, not only by core autism traits. Consistent with this, the regional pattern of cortical differences in autism correlates positively with that of major depressive disorder in a large multisite ENIGMA sample (Pagán et al., 2026). Another study found that among autistic people, concomitant symptoms were associated with common-variant genetic liability for other coexisting conditions, and not simply increased liability for autism (Okewole et al., 2026). Cluster 1 may therefore represent a more complex subgroup, marked by greater co-occurring psychopathology and higher genetic liability for MDD, that could be at elevated risk for co-occurring challenges. This aligns with the possibility that added genetic vulnerability, and not the autistic experience alone, contributes to these difficulties. Because co-occurring conditions are more prevalent in autism than in the general population (Lai et al., 2019), models restricted to core traits and autism liability may overlook this axis of variation.

Several limitations of this study motivate future work. Due to the deep phenotyping and requirement for completeness across all modalities, we were limited to 116 participants in our autism sample and it was not possible to replicate in an independent cohort. Thus, our findings are exploratory and these clusters should be treated as a proof-of-concept for a model-selection framework. Secondly, external validation was constrained by missingness for the SCQ and Vineland. Future work may address this limitation by leveraging multi-site consortium data such as ENIGMA-ASD, which collects rsfMRI, genetic, and behavioral measures (Hoogman et al., 2022; Pagán et al., 2026). Additionally, our sample consisted of autistic participants without intellectual disability, and findings may not extend to the full breadth of the autism spectrum. Future work through initiatives such as Aligning Research to Impact Autism should test subtypes across a wider range of presentations. Finally, our aim was not to identify definitive biomarkers that uniquely characterize autism subtypes, but to demonstrate the value of moving beyond case-control analyses toward subtyping that more comprehensively investigates autism heterogeneity.

From a methodological perspective, this study offers three key advances. First, because clustering solutions, like the results of any model with tunable parameters, depend on analytic choices, we treated SNF hyperparameter selection as a model-selection problem and chose the most stable solution, not a single a priori parameter set. Second, integrating measures across scales that extend beyond core autism traits recovered subgroups with distinct neurobiological and behavioral profiles. Third, the subgroups were externally validated by held-out clinical measures to support that the clusters reflect real and behaviorally meaningful structure. Together, these findings point towards a mechanistic, subgroup-informed account of autism and provide a framework that can be tested at scale in future studies.

## Acknowledgements

This research was supported by the National Institute of Mental Health (NIH K01MH135160 to K.E.L.; K01MH135289 to L.M.H; R01 MH100028, R01 MH117982), the National Institutes of Health (NIH P50 HD055784, NICHD BBDA T32 Fellowship T32HD091059 to C.R.; S10OD038249 to J.D.V.H.), and the UCLA Division of Graduate Education (Eugene Cota-Robles Fellowship to C.R.).

## Layman Summary

Autism is characterized by wide variability in strengths and challenges. To understand why, we combined brain imaging (MRI), genetic, and behavioral data from 116 autistic youth and found that they split meaningfully into two groups. One subgroup had more pronounced autism and behavioral difficulties, increased connectivity between two brain systems (one that detects important stimuli and another that supports cognitive control), and a higher genetic likelihood for major depressive disorder. These neurobiological differences were not apparent when all autism participants were analyzed together as one group.

## References

Abbott, A. E., Nair, A., Keown, C. L., Datko, M., Jahedi, A., Fishman, I., & Müller, R.-A. (2016). Patterns of Atypical Functional Connectivity and Behavioral Links in Autism Differ Between Default, Salience, and Executive Networks. Cerebral Cortex, 26(10), 4034–4045. 10.1093/cercor/bhv191

Achenbach, T. M., & Rescorla, L. A. (2001). Manual for the ASEBA School-Age Forms & Profiles. University of Vermont, Research Center for Children, Youth, & Families.

Adams, M. J., Streit, F., Meng, X., Awasthi, S., Adey, B. N., Choi, K. W., Chundru, V. K., Coleman, J. R. I., Ferwerda, B., Foo, J. C., Gerring, Z. F., Giannakopoulou, O., Gupta, P., Hall, A. S. M., Harder, A., Howard, D. M., Hübel, C., Kwong, A. S. F., Levey, D. F., … McIntosh, A. M. (2025). Trans-ancestry genome-wide study of depression identifies 697 associations implicating cell types and pharmacotherapies. Cell, 188(3), 640–652.e9. 10.1016/j.cell.2024.12.002

Agelink van Rentergem, J. A., Deserno, M. K., & Geurts, H.M. (2021). Validation strategies for subtypes in psychiatry: A systematic review of research on autism spectrum disorder. Clinical Psychology Review, 87, 102033. 10.1016/j.cpr.2021.102033

American Psychiatric Association. (2013). Diagnostic and Statistical Manual of Mental Disorders (Fifth Edition). American Psychiatric Association. 10.1176/appi.books.9780890425596

Benjamini, Y., & Hochberg, Y. (1995). Controlling the False Discovery Rate: A Practical and Powerful Approach to Multiple Testing. Journal of the Royal Statistical Society Series B: Statistical Methodology, 57(1), 289–300. 10.1111/j.2517-6161.1995.tb02031.x

Bodfish, J. W., Symons, F. J., Parker, D. E., & Lewis, M. H. (2000). Varieties of Repetitive Behavior in Autism: Comparisons to Mental Retardation. Journal of Autism and Developmental Disorders, 30(3), 237–243. 10.1023/A:1005596502855

Caruana, R., Elhawary, M., Nguyen, N., & Smith, C. (2006). Meta Clustering. Sixth International Conference on Data Mining (ICDM*’*06), 107–118. 10.1109/ICDM.2006.103

Cociu, B. A., Das, S., Billeci, L., Jamal, W., Maharatna, K., Calderoni, S., Narzisi, A., & Muratori, F. (2018). Multimodal Functional and Structural Brain Connectivity Analysis in Autism: A Preliminary Integrated Approach With EEG, fMRI, and DTI. IEEE Transactions on Cognitive and Developmental Systems, 10(2), 213–226. 10.1109/TCDS.2017.2680408

Constantino, J. N., & Gruber, C. P. (2012). Social Responsiveness Scale, Second Edition (SRS-2). Western Psychological Services.

Cox, R. W. (1996). AFNI: Software for Analysis and Visualization of Functional Magnetic Resonance Neuroimages. Computers and Biomedical Research, 29(3), 162–173. 10.1006/cbmr.1996.0014

Das, S., Forer, L., Schönherr, S., Sidore, C., Locke, A. E., Kwong, A., Vrieze, S. I., Chew, E. Y., Levy, S., McGue, M., Schlessinger, D., Stambolian, D., Loh, P.-R., Iacono, W. G., Swaroop, A., Scott, L. J., Cucca, F., Kronenberg, F., Boehnke, M., … Fuchsberger, C. (2016). Next-generation genotype imputation service and methods. Nature Genetics, 48(10), 1284–1287. 10.1038/ng.3656

Duan, X., Shan, X., Uddin, L. Q., & Chen, H. (2025). The Future of Disentangling the Heterogeneity of Autism With Neuroimaging Studies. Biological Psychiatry, 97(5), 428–438. 10.1016/j.biopsych.2024.08.008

Elton, A., Di Martino, A., Hazlett, H. C., & Gao, W. (2016). Neural Connectivity Evidence for a Categorical-Dimensional Hybrid Model of Autism Spectrum Disorder. Biological Psychiatry, 80(2), 120–128. 10.1016/j.biopsych.2015.10.020

Esteban, O., Markiewicz, C. J., Blair, R. W., Moodie, C. A., Isik, A. I., Erramuzpe, A., Kent, J. D., Goncalves, M., DuPre, E., Snyder, M., Oya, H., Ghosh, S. S., Wright, J., Durnez, J., Poldrack, R. A., & Gorgolewski, K. J. (2019). fMRIPrep: A robust preprocessing pipeline for functional MRI. Nature Methods, 16(1), 111–116. 10.1038/s41592-018-0235-4

Euesden, J., Lewis, C. M., & O’Reilly, P. F. (2015). PRSice: Polygenic Risk Score software. Bioinformatics, 31(9), 1466–1468. 10.1093/bioinformatics/btu848

Feczko, E., Balba, N. M., Miranda-Dominguez, O., Cordova, M., Karalunas, S. L., Irwin, L., Demeter, D. V., Hill, A. P., Langhorst, B. H., Grieser Painter, J., Van Santen, J., Fombonne, E. J., Nigg, J. T., & Fair, D. A. (2018). Subtyping cognitive profiles in Autism Spectrum Disorder using a Functional Random Forest algorithm. NeuroImage, 172, 674–688. 10.1016/j.neuroimage.2017.12.044

Fuchsberger, C., Abecasis, G. R., & Hinds, D. A. (2015). minimac2: Faster genotype imputation. Bioinformatics, 31(5), 782–784. 10.1093/bioinformatics/btu704

Furnier, S. M., Ellis Weismer, S., Rubenstein, E., Gangnon, R., Rosenberg, S., Nadler, C., Wiggins, L. D., & Durkin, M. S. (2024). Using adaptive behavior scores to convey level of functioning in children with autism spectrum disorder: Evidence from the Study to Explore Early Development. Autism, 28(5), 1135–1149. 10.1177/13623613231193194

Gao, L., Qiao, S., Zhang, Y., Zhang, T., Lu, H., & Guo, X. (2025). Parsing the heterogeneity of brain structure and function in male children with autism spectrum disorder: A multimodal MRI study. Brain Imaging and Behavior, 19(2), 407–420. 10.1007/s11682-025-00978-y

Ge, T., Irvin, M. R., Patki, A., Srinivasasainagendra, V., Lin, Y.-F., Tiwari, H. K., Armstrong, N. D., Benoit, B., Chen, C.-Y., Choi, K. W., Cimino, J. J., Davis, B. H., Dikilitas, O., Etheridge, B., Feng, Y.-C. A., Gainer, V., Huang, H., Jarvik, G. P., Kachulis, C., … Karlson, E. W. (2022). Development and validation of a trans-ancestry polygenic risk score for type 2 diabetes in diverse populations. Genome Medicine, 14(1), 70. 10.1186/s13073-022-01074-2

Gioia, G. A., Guy, S. C., Isquith, P. K., & Kenworthy, L. (2000). Behavior Rating Inventory of Executive Function. Psychological Assessment Resources.

Green, S. A., Hernandez, L., Bookheimer, S. Y., & Dapretto, M. (2016). Salience Network Connectivity in Autism Is Related to Brain and Behavioral Markers of Sensory Overresponsivity. Journal of the American Academy of Child & Adolescent Psychiatry, 55(7), 618–626.e1. 10.1016/j.jaac.2016.04.013

Grove, J., BUPGEN, 23andMe Research Team, Ripke, S., Als, J., Mattheisen, M., Walters, R. K., Won, H., Pallesen, J., Agerbo, E., Andreassen, O. A., Anney, R., Awashti, S., Belliveau, R., Bettella, F., Buxbaum, J. D., Bybjerg-Grauholm, J., Bækvad-Hansen, M., Cerrato, F., … Børglum, A. D. (2019). Identification of common genetic risk variants for autism spectrum disorder. Nature Genetics, 51(3), 431–444. 10.1038/s41588-019-0344-8

Hoogman, M., Van Rooij, D., Klein, M., Boedhoe, P., Ilioska, I., Li, T., Patel, Y., Postema, M. C., Zhang-James, Y., Anagnostou, E., Arango, C., Auzias, G., Banaschewski, T., Bau, C. H. D., Behrmann, M., Bellgrove, M. A., Brandeis, D., Brem, S., Busatto, G. F., … Franke, B. (2022). Consortium neuroscience of attention deficit/hyperactivity disorder and autism spectrum disorder: The ENIGMA adventure. Human Brain Mapping, 43(1), 37–55. 10.1002/hbm.25029

Ilioska, I., Oldehinkel, M., Llera, A., Chopra, S., Looden, T., Chauvin, R., Van Rooij, D., Floris, D. L., Tillmann, J., Moessnang, C., Banaschewski, T., Holt, R. J., Loth, E., Charman, T., Murphy, D. G. M., Ecker, C., Mennes, M., Beckmann, C. F., Fornito, A., & Buitelaar, J. K. (2023). Connectome-wide Mega-analysis Reveals Robust Patterns of Atypical Functional Connectivity in Autism. Biological Psychiatry, 94(1), 29–39. 10.1016/j.biopsych.2022.12.018

Jacobs, G. R., Voineskos, A. N., Hawco, C., Stefanik, L., Forde, N. J., Dickie, E. W., Lai, M.-C., Szatmari, P., Schachar, R., Crosbie, J., Arnold, P. D., Goldenberg, A., Erdman, L., & Ameis, S. H. (2021). Integration of brain and behavior measures for identification of data-driven groups cutting across children with ASD, ADHD, or OCD. Neuropsychopharmacology, 46(3), 643–653. 10.1038/s41386-020-00902-6

Jenkinson, M., & Smith, S. (2001). A global optimisation method for robust affine registration of brain images. Medical Image Analysis, 5(2), 143–156. 10.1016/S1361-8415(01)00036-6

Jones, S. E., Lane, J. M., Wood, A. R., Van Hees, V. T., Tyrrell, J., Beaumont, R. N., Jeffries, A. R., Dashti, H. S., Hillsdon, M., Ruth, K. S., Tuke, M. A., Yaghootkar, H., Sharp, S. A., Jie, Y., Thompson, W. D., Harrison, J. W., Dawes, A., Byrne, E. M., Tiemeier, H., … Weedon, M. N. (2019). Genome-wide association analyses of chronotype in 697,828 individuals provides insights into circadian rhythms. Nature Communications, 10(1), 343. 10.1038/s41467-018-08259-7

Keown, C. L., Shih, P., Nair, A., Peterson, N., Mulvey, M. E., & Müller, R.-A. (2013). Local Functional Overconnectivity in Posterior Brain Regions Is Associated with Symptom Severity in Autism Spectrum Disorders. Cell Reports, 5(3), 567–572. 10.1016/j.celrep.2013.10.003

Kraper, C. K., Kenworthy, L., Popal, H., Martin, A., & Wallace, G. L. (2017). The Gap Between Adaptive Behavior and Intelligence in Autism Persists into Young Adulthood and is Linked to Psychiatric Co-morbidities. Journal of Autism and Developmental Disorders, 47(10), 3007–3017. 10.1007/s10803-017-3213-2

Lai, M.-C., Kassee, C., Besney, R., Bonato, S., Hull, L., Mandy, W., Szatmari, P., & Ameis, S. H. (2019). Prevalence of co-occurring mental health diagnoses in the autism population: A systematic review and meta-analysis. The Lancet Psychiatry, 6(10), 819–829. 10.1016/S2215-0366(19)30289-5

Lai, M.-C., Lombardo, M. V., & Baron-Cohen, S. (2014). Autism. The Lancet, 383(9920), 896–910. 10.1016/S0140-6736(13)61539-1

Lawrence, K. E., Hernandez, L. M., Bookheimer, S. Y., & Dapretto, M. (2019). Atypical longitudinal development of functional connectivity in adolescents with autism spectrum disorder. Autism Research, 12(1), 53–65. 10.1002/aur.1971

Lawrence, K. E., Hernandez, L. M., Bowman, H. C., Padgaonkar, N. T., Fuster, E., Jack, A., Aylward, E., Gaab, N., Van Horn, J. D., Bernier, R. A., Geschwind, D. H., McPartland, J. C., Nelson, C. A., Webb, S. J., Pelphrey, K. A., Green, S. A., Bookheimer, S. Y., Dapretto, M., & GENDAAR Consortium. (2020). Sex Differences in Functional Connectivity of the Salience, Default Mode, and Central Executive Networks in Youth with ASD. Cerebral Cortex, 30(9), 5107–5120. 10.1093/cercor/bhaa105

Leblond, C. S., Rolland, T., Barthome, E., Mougin, Z., Fleury, M., Ecker, C., Bonnot-Briey, S., Cliquet, F., Tabet, A.-C., Maruani, A., Chaumette, B., Green, J., Delorme, R., & Bourgeron, T. (2024). A Genetic Bridge Between Medicine and Neurodiversity for Autism. Annual Review of Genetics, 58(1), 487–512. 10.1146/annurev-genet-111523-102614

Lee, P. H., Anttila, V., Won, H., Feng, Y.-C. A., Rosenthal, J., Zhu, Z., Tucker-Drob, E. M., Nivard, M. G., Grotzinger, A. D., Posthuma, D., Wang, M. M.-J., Yu, D., Stahl, E. A., Walters, R. K., Anney, R. J. L., Duncan, L. E., Ge, T., Adolfsson, R., Banaschewski, T., … Smoller, J. W. (2019). Genomic Relationships, Novel Loci, and Pleiotropic Mechanisms across Eight Psychiatric Disorders. Cell, 179(7), 1469–1482.e11. 10.1016/j.cell.2019.11.020

Libero, L. E., DeRamus, T. P., Lahti, A. C., Deshpande, G., & Kana, R. K. (2015). Multimodal neuroimaging based classification of autism spectrum disorder using anatomical, neurochemical, and white matter correlates. Cortex, 66, 46–59. 10.1016/j.cortex.2015.02.008

Lombardo, M. V., Lai, M.-C., & Baron-Cohen, S. (2019). Big data approaches to decomposing heterogeneity across the autism spectrum. Molecular Psychiatry, 24(10), 1435–1450. 10.1038/s41380-018-0321-0

Lord, C., Risi, S., Lambrecht, L., Cook, E. H., Leventhal, B. L., DiLavore, P. C., Pickles, A., & Rutter, M. (2000). The Autism Diagnostic Observation Schedule–Generic: A Standard Measure of Social and Communication Deficits Associated with the Spectrum of Autism. Journal of Autism and Developmental Disorders, 30(3), 205–223. 10.1023/A:1005592401947

Lord, C., Rutter, M., & Le Couteur, A. (1994). Autism Diagnostic Interview-Revised: A revised version of a diagnostic interview for caregivers of individuals with possible pervasive developmental disorders. Journal of Autism and Developmental Disorders, 24(5), 659–685. 10.1007/BF02172145

Lord, C., Rutter, M., DiLavore, P. C., Risi, S., & Bishop, S. L. (2012). Autism Diagnostic Observation Schedule, Second Edition (ADOS-2) Manual (Part I): Modules 1–4. Western Psychological Services.

Mandelli, V., Landi, I., Busuoli, E. M., Courchesne, E., Pierce, K., & Lombardo, M. V. (2023). Prognostic early snapshot stratification of autism based on adaptive functioning. Nature Mental Health, 1(5), 327–336. 10.1038/s44220-023-00056-6

Marquand, A. F., Rezek, I., Buitelaar, J., & Beckmann, C. F. (2016). Understanding Heterogeneity in Clinical Cohorts Using Normative Models: Beyond Case-Control Studies. Biological Psychiatry, 80(7), 552–561. 10.1016/j.biopsych.2015.12.023

Marquand, A. F., Wolfers, T., Mennes, M., Buitelaar, J., & Beckmann, C. F. (2016). Beyond Lumping and Splitting: A Review of Computational Approaches for Stratifying Psychiatric Disorders. Biological Psychiatry: Cognitive Neuroscience and Neuroimaging, 1(5), 433–447. 10.1016/j.bpsc.2016.04.002

Mason, D., Capp, S. J., Stewart, G. R., Kempton, M. J., Glaser, K., Howlin, P., & Happé, F. (2021). A Meta-analysis of Outcome Studies of Autistic Adults: Quantifying Effect Size, Quality, and Meta-regression. Journal of Autism and Developmental Disorders, 51(9), 3165–3179. 10.1007/s10803-020-04763-2

McQuaid, G. A., Pelphrey, K. A., Bookheimer, S. Y., Dapretto, M., Webb, S. J., Bernier, R. A., McPartland, J. C., Van Horn, J. D., & Wallace, G. L. (2021). The gap between IQ and adaptive functioning in autism spectrum disorder: Disentangling diagnostic and sex differences. Autism, 25(6), 1565–1579. 10.1177/1362361321995620

Meng, X., Navoly, G., Giannakopoulou, O., Levey, D. F., Koller, D., Pathak, G. A., Koen, N., Lin, K., Adams, M. J., Rentería, M. E., Feng, Y., Gaziano, J. M., Stein, D. J., Zar, H. J., Campbell, M. L., Van Heel, D. A., Trivedi, B., Finer, S., McQuillin, A., … Kuchenbaecker, K. (2024). Multi-ancestry genome-wide association study of major depression aids locus discovery, fine mapping, gene prioritization and causal inference. Nature Genetics, 56(2), 222–233. 10.1038/s41588-023-01596-4

Menon, B. (2019). Towards a new model of understanding – The triple network, psychopathology and the structure of the mind. Medical Hypotheses, 133, 109385. 10.1016/j.mehy.2019.109385

Menon, V. (2011). Large-scale brain networks and psychopathology: A unifying triple network model. Trends in Cognitive Sciences, 15(10), 483–506. 10.1016/j.tics.2011.08.003

Menon, V., & Uddin, L. Q. (2010). Saliency, switching, attention and control: A network model of insula function. Brain Structure and Function, 214(5–6), 655–667. 10.1007/s00429-010-0262-0

Okewole, A., Bourque, V.-R., Koko, M., Huguet, G., Borglum, A. D., Grove, J., Jacquemont, S., Baron-Cohen, S., & Warrier, V. (2026). Common genetic variants are associated with increased likelihood of latent co-occurring neurodevelopmental and mental health factors among autistic individuals. Molecular Psychiatry. 10.1038/s41380-026-03880-1

Padmanabhan, A., Lynch, C. J., Schaer, M., & Menon, V. (2017). The Default Mode Network in Autism. Biological Psychiatry: Cognitive Neuroscience and Neuroimaging, 2(6), 476–486. 10.1016/j.bpsc.2017.04.004

Pagán, A., Lawrence, K. E., Buitelaar, J., Gao, S., Thompson, P. M., Ma, Y., Cosgrove, K. T., Laezza, F., Hafeman, D. M., Donohue, B., Adhikari, B. M., Pillai, A., Jahanshad, N., Li, W., Thomopoulos, S., Loveland, K. A., Acierno, R., Warner, A., Montiel-Nava, C., … Kochunov, P. (2026). The Regional Vulnerability Index (RVI) as a Neuroimaging-Based Biomarker for Autism: Associations with Likelihood, Cognition, and Longitudinal Social Outcomes [Preprint]. bioRxiv. 10.64898/2026.05.19.726341

Perets, N., Kerem, L., Waiskopf, N., Horesh, N., Goldman, I., Avichzer, J., Bril, D., Tobelaim, W., Barashi, M., David, L., & Tenenbaum, A. (2026). Patient-derived brain organoids reveal divergent neuronal activity across subpopulations of autism spectrum disorder. Translational Psychiatry, 16(1), 164. 10.1038/s41398-026-03890-1

Power, J. D., Mitra, A., Laumann, T. O., Snyder, A. Z., Schlaggar, B. L., & Petersen, S. E. (2014). Methods to detect, characterize, and remove motion artifact in resting state fMRI. NeuroImage, 84, 320–341. 10.1016/j.neuroimage.2013.08.048

Pruim, R. H. R., Mennes, M., Van Rooij, D., Llera, A., Buitelaar, J. K., & Beckmann, C. F. (2015). ICA-AROMA: A robust ICA-based strategy for removing motion artifacts from fMRI data. NeuroImage, 112, 267–277. 10.1016/j.neuroimage.2015.02.064

Purcell, S., Neale, B., Todd-Brown, K., Thomas, L., Ferreira, M. A. R., Bender, D., Maller, J., Sklar, P., De Bakker, P. I. W., Daly, M. J., & Sham, P. C. (2007). PLINK: A Tool Set for Whole-Genome Association and Population-Based Linkage Analyses. The American Journal of Human Genetics, 81(3), 559–575. 10.1086/519795

Ross, C. A., & Margolis, R. L. (2019). Research Domain Criteria: Strengths, Weaknesses, and Potential Alternatives for Future Psychiatric Research. Complex Psychiatry, 5(4), 218–236. 10.1159/000501797

Ruan, Y., Lin, Y.-F., Feng, Y.-C. A., Chen, C.-Y., Lam, M., Guo, Z., Stanley Global Asia Initiatives, Ahn, Y. M., Akiyama, K., Arai, M., Baek, J. H., Chen, W. J., Chung, Y.-C., Feng, G., Fujii, K., Glatt, S. J., Ha, K., Hattori, K., Higuchi, T., … Ge, T. (2022). Improving polygenic prediction in ancestrally diverse populations. Nature Genetics, 54(5), 573–580. 10.1038/s41588-022-01054-7

Rudie, J. D., & Dapretto, M. (2013). Convergent Evidence of Brain Overconnectivity in Children with Autism? Cell Reports, 5(3), 565–566. 10.1016/j.celrep.2013.10.043

Rutter, M., Bailey, A., & Lord, C. (2003). The Social Communication Questionnaire (SCQ): Manual. Western Psychological Services.

Shulman, C., Peretz-Bornstein, Y., Kagya, S., & Shalom, D. B. (2026). Sensory Subgroups in Autism: The Role of Cognitive Abilities. Journal of Autism and Developmental Disorders. 10.1007/s10803-026-07230-6

Smith, S. M., Jenkinson, M., Woolrich, M. W., Beckmann, C. F., Behrens, T. E. J., Johansen-Berg, H., Bannister, P. R., De Luca, M., Drobnjak, I., Flitney, D. E., Niazy, R. K., Saunders, J., Vickers, J., Zhang, Y., De Stefano, N., Brady, J. M., & Matthews, P. M. (2004). Advances in functional and structural MR image analysis and implementation as FSL. NeuroImage, 23(Suppl. 1), S208– S219. 10.1016/j.neuroimage.2004.07.051

Song, E. J., Tozzi, L., & Williams, L. M. (2024). Brain Circuit–Derived Biotypes for Treatment Selection in Mood Disorders: A Critical Review and Illustration of a Functional Neuroimaging Tool for Clinical Translation. Biological Psychiatry, 96(7), 552–563. 10.1016/j.biopsych.2024.03.016

Sparrow, S. S., Cicchetti, D. V., & Saulnier, C. A. (2016). Vineland Adaptive Behavior Scales, Third Edition (Vineland-3). Pearson.

Stefanik, L., Erdman, L., Ameis, S. H., Foussias, G., Mulsant, B. H., Behdinan, T., Goldenberg, A., O’Donnell, L. J., & Voineskos, A. N. (2018). Brain-Behavior Participant Similarity Networks Among Youth and Emerging Adults with Schizophrenia Spectrum, Autism Spectrum, or Bipolar Disorder and Matched Controls. Neuropsychopharmacology, 43(5), 1180–1188. 10.1038/npp.2017.274

Strom, N. I., Verhulst, B., Bacanu, S.-A., Cheesman, R., Purves, K. L., Gedik, H., Mitchell, B. L., Kwong, A. S., Faucon, A. B., Singh, K., Medland, S., Colodro-Conde, L., Krebs, K., Hoffmann, P., Herms, S., Gehlen, J., Ripke, S., Awasthi, S., Palviainen, T., … Hettema, J. M. (2026). Genome-wide association study of major anxiety disorders in 122,341 European-ancestry cases identifies 58 loci and highlights GABAergic signaling. Nature Genetics, 58(2), 275–288. 10.1038/s41588-025-02485-8

Taliun, D., Harris, D. N., Kessler, M. D., Carlson, J., Szpiech, Z. A., Torres, R., Taliun, S. A. G., Corvelo, A., Gogarten, S. M., Kang, H. M., Pitsillides, A. N., LeFaive, J., Lee, S., Tian, X., Browning, B. L., Das, S., Emde, A.-K., Clarke, W. E., Loesch, D. P., … Abecasis, G. R. (2021). Sequencing of 53,831 diverse genomes from the NHLBI TOPMed Program. Nature, 590(7845), 290–299. 10.1038/s41586-021-03205-y

The 1000 Genomes Project Consortium. (2015). A global reference for human genetic variation. Nature, 526(7571), 68–74. 10.1038/nature15393

Tillmann, J., San José Cáceres, A., Chatham, C. H., Crawley, D., Holt, R., Oakley, B., Banaschewski, T., Baron-Cohen, S., Bölte, S., Buitelaar, J. K., Durston, S., Ham, L., Loth, E., Simonoff, E., Spooren, W., Murphy, D. G., Charman, T., & the EU-AIMS LEAP group. (2019). Investigating the factors underlying adaptive functioning in autism in the EU-AIMS Longitudinal European Autism Project. Autism Research, 12(4), 645–657. 10.1002/aur.2081

Trubetskoy, V., Pardiñas, A. F., Qi, T., Panagiotaropoulou, G., Awasthi, S., Bigdeli, T. B., Bryois, J., Chen, C.-Y., Dennison, C. A., Hall, L. S., Lam, M., Watanabe, K., Frei, O., Ge, T., Harwood, J. C., Koopmans, F., Magnusson, S., Richards, A. L., Sidorenko, J., … Van Os, J. (2022). Mapping genomic loci implicates genes and synaptic biology in schizophrenia. Nature, 604(7906), 502–508. 10.1038/s41586-022-04434-5

Uddin, L. Q., & Menon, V. (2009). The anterior insula in autism: Under-connected and under-examined. Neuroscience & Biobehavioral Reviews, 33(8), 1198–1203. 10.1016/j.neubiorev.2009.06.002

Uddin, L. Q., Supekar, K. S., Ryali, S., & Menon, V. (2011). Dynamic Reconfiguration of Structural and Functional Connectivity Across Core Neurocognitive Brain Networks with Development. The Journal of Neuroscience, 31(50), 18578–18589. 10.1523/JNEUROSCI.4465-11.2011

Uddin, L. Q., Supekar, K., Lynch, C. J., Cheng, K. M., Odriozola, P., Barth, M. E., Phillips, J., Feinstein, C., Abrams, D. A., & Menon, V. (2015). Brain State Differentiation and Behavioral Inflexibility in Autism. Cerebral Cortex, 25(12), 4740–4747. 10.1093/cercor/bhu161

van der Laan, C. M., Ip, H. F., Schipper, M., Hottenga, J.-J., St Pourcain, B., Zayats, T., Pool, R., Krapohl, E. M. L., Brikell, I., Soler Artigas, M., Cabana-Domínguez, J., Llonga, N., Nolte, I. M., Bolhuis, K., Palviainen, T., Zafarmand, H., Gordon, S., Aliev, F., Burt, S. A., … Boomsma, D. I. (2025). Genome-wide association meta-analysis of childhood ADHD symptoms and diagnosis identifies new loci and potential effector genes. Nature Genetics, 57(10), 2427–2435. 10.1038/s41588-025-02295-y

Velayudhan, P. S., Xu, X., Kallurkar, P., Balbon, A. P., Secara, M. T., Taback, A., Sabac, D., Chan, N., Ma, S., Wang, B., Felsky, D., Ameis, S. H., Cox, B., Hawco, C., Erdman, L., & Wheeler, A. L. (2026). *metasnf: Meta Clustering with Similarity Network Fusion in R* (arXiv:2410.17976). arXiv. 10.48550/arXiv.2410.17976

Wang, B., Mezlini, A. M., Demir, F., Fiume, M., Tu, Z., Brudno, M., Haibe-Kains, B., & Goldenberg, A. (2014). Similarity network fusion for aggregating data types on a genomic scale. Nature Methods, 11(3), 333–337. 10.1038/nmeth.2810

Wang, C., Hayes, R., Roeder, K., & Jalbrzikowski, M. (2023). Neurobiological Clusters Are Associated With Trajectories of Overall Psychopathology in Youth. Biological Psychiatry: Cognitive Neuroscience and Neuroimaging, 8(8), 852–863. 10.1016/j.bpsc.2023.04.007

Warrier, V., Zhang, X., Reed, P., Havdahl, A., Moore, T. M., Cliquet, F., Leblond, C. S., Rolland, T., Rosengren, A., EU-AIMS LEAP, Caceres, A. S. J., Hayward, H., Crawley, D., Faulkner, J., Sabet, J., Ellis, C., Oakley, B., Loth, E., Charman, T., … Baron-Cohen, S. (2022). Genetic correlates of phenotypic heterogeneity in autism. Nature Genetics, 54(9), 1293–1304. 10.1038/s41588-022-01072-5

Willsey, H. R., Willsey, A. J., Wang, B., & State, M. W. (2022). Genomics, convergent neuroscience and progress in understanding autism spectrum disorder. Nature Reviews Neuroscience, 23(6), 323–341. 10.1038/s41583-022-00576-7

Xiao, Y., Wen, T. H., Kupis, L., Eyler, L. T., Goel, D., Vaux, K., Lombardo, M. V., Lewis, N. E., Pierce, K., & Courchesne, E. (2022). Neural responses to affective speech, including motherese, map onto clinical and social eye tracking profiles in toddlers with ASD. Nature Human Behaviour, 6(3), 443–454. 10.1038/s41562-021-01237-y

Zahiri, J., Mirzaie, M., Duan, K., Xiao, Y., Aamodt, C., Yang, X., Nazari, S., Andreason, C., Lopez, L., Barnes, C. C., Arias, S., Nalabolu, S., Garmire, L., Wang, T., Hoekzema, K., Eichler, E. E., Pierce, K., Lewis, N. E., & Courchesne, E. (2024). Beyond the Spectrum: Subtype-Specific Molecular Insights into Autism Spectrum Disorder Via Multimodal Data Integration [Preprint]. medRxiv. 10.1101/2024.09.17.24313857

Zhou, X., Feliciano, P., Shu, C., Wang, T., Astrovskaya, I., Hall, J. B., Obiajulu, J. U., Wright, J. R., Murali, S. C., Xu, S. X., Brueggeman, L., Thomas, T. R., Marchenko, O., Fleisch, C., Barns, S. D., Snyder, L. G., Han, B., Chang, T. S., Turner, T. N., … Chung, W. K. (2022). Integrating de novo and inherited variants in 42,607 autism cases identifies mutations in new moderate-risk genes. Nature Genetics, 54(9), 1305–1319. 10.1038/s41588-022-01148-2

