## Supporting Information for "Multi-scale subtyping of autism heterogeneity: Integration of genes, brain networks, and behavior"

**Supplementary Materials**

### Supplementary Material 1

**Available Participants per Modality and Measure.** Number of participants with data for each SNF input and each held-out external validation measure, by diagnostic group.

***SNF input measures***

| **Measure** | **Autism (N = 116)** | **TD (N = 139)** |
| --- | --- | --- |
| rsfMRI (N = 255) | 116 | 139 |
| Genetics (N = 249) | 116 | 133 |
| BRIEF (N = 238) | 116 | 122 |
| CBCL (N = 244) | 116 | 128 |
| RBS-R (N = 249) | 116 | 133 |
| SRS (N = 255) | 116 | 139 |

***External validation measures***

| **Measure** | **Cluster 1 (N = 71)** | **Cluster 2 (N = 45)** |
| --- | --- | --- |
| ADI-R (N = 116) | 71 | 45 |
| ADOS-2 (N = 101) | 62 | 39 |
| SCQ (N = 64) | 41 | 23 |
| Vineland (N = 64) | 41 | 23 |

*Note.* TD = typically developing; BRIEF = Behavior Rating Inventory of Executive Function; CBCL = Child Behavior Checklist; RBS-R = Repetitive Behavior Scale–Revised; SRS = Social Responsiveness Scale; ADI-R = Autism Diagnostic Interview–Revised; ADOS-2 = Autism Diagnostic Observation Schedule, Second Edition; SCQ = Social Communication Questionnaire; Vineland = Vineland Adaptive Behavior Scales. Held-out measures were not used to derive the clusters.

### Supplementary Material 2

**Detailed Neuroimaging Protocols.** Acquisition and preprocessing protocols for the rsfMRI data.

***Resting-state functional MRI acquisition***

Eyes-open rsfMRI scans were collected while participants viewed a fixation cross (Trio: repetition time = 2000 ms, echo time = 30 ms, field of view = 192 mm, 34 slices, slice thickness = 4 mm, in-plane voxel size = 3 × 3 mm, acquisition time = 5.5 min; or repetition time = 3000 ms, echo time = 28 ms, field of view = 192 mm, 34 slices, slice thickness = 4 mm, in-plane voxel size = 3 × 3 mm, acquisition time = 6 min; Prisma: repetition time = 2000 ms, echo time = 30 ms, field of view = 192 mm, 34 slices, slice thickness = 4 mm, in-plane voxel size = 3 × 3 mm, acquisition time = 5.5 min). A high-resolution matched-bandwidth scan, coplanar to the functional scan, was acquired for distortion correction and registration (Trio: repetition time = 5000 ms, echo time = 34 ms, field of view = 192 mm, 34 or 36 slices, slice thickness = 4 mm, in-plane voxel size = 1.5 × 1.5 mm; Prisma: repetition time = 5000 ms, echo time = 35 ms, field of view = 192 mm, 34 slices, slice thickness = 4 mm, in-plane voxel size = 1.5 × 1.5 mm).

***Preprocessing***

rsfMRI data were preprocessed with FMRIB’s Software Library (FSL; Smith et al., 2004) and Analysis of Functional NeuroImages (AFNI; Cox, 1996). Steps included skull stripping, motion correction, and spatial smoothing with a 6-mm full-width at half-maximum Gaussian kernel. Registration used FMRIB’s Linear Image Registration Tool (FLIRT; Jenkinson & Smith, 2001): each participant’s resting-state scan was linearly registered to their matched-bandwidth coplanar image (6 degrees of freedom) and then to the standard MNI152 2-mm brain (12 degrees of freedom). Motion and noise components were removed at the single-subject level with the automatic independent component classifier ICA-AROMA (Pruim et al., 2015), followed by band-pass filtering (0.01–0.1 Hz). Finally, mean white matter, cerebrospinal fluid, and global signal time series and their temporal derivatives were included as nuisance regressors (Power et al., 2014).

### Supplementary Material 3

**Peak MNI Coordinates.** Peak MNI coordinates of the Default Mode, Salience, and Central Executive Network nodes used as rsfMRI seeds.

| **Network** | **Node** | **MNI (x, y, z)** | **Source** |
| --- | --- | --- | --- |
| DMN | Posterior cingulate cortex (PCC) | −6, −44, 34 | Uddin et al., 2011 |
| DMN | Ventromedial prefrontal cortex (vmPFC) | −2, 38, −12 | Uddin et al., 2011 |
| SN | Anterior cingulate cortex (ACC) | 6, 24, 32 | Uddin et al., 2011 |
| SN | Left frontoinsular cortex (FIC) | −34, 20, −8 | Uddin et al., 2011 |
| SN | Right frontoinsular cortex (FIC) | 39, 23, −4 | Uddin et al., 2011 |
| CEN | Left posterior parietal cortex (PPC) | −40, −56, 44 | Uddin et al., 2011 |
| CEN | Right posterior parietal cortex (PPC) | 52, −52, 50 | Uddin et al., 2011 |
| CEN | Left dorsolateral prefrontal cortex (dlPFC) | −46, 20, 44 | Uddin et al., 2011 |
| CEN | Right dorsolateral prefrontal cortex (dlPFC) | 46, 20, 44 | Uddin et al., 2011 |

*Note.* DMN = Default Mode Network; SN = Salience Network; CEN = Central Executive Network.

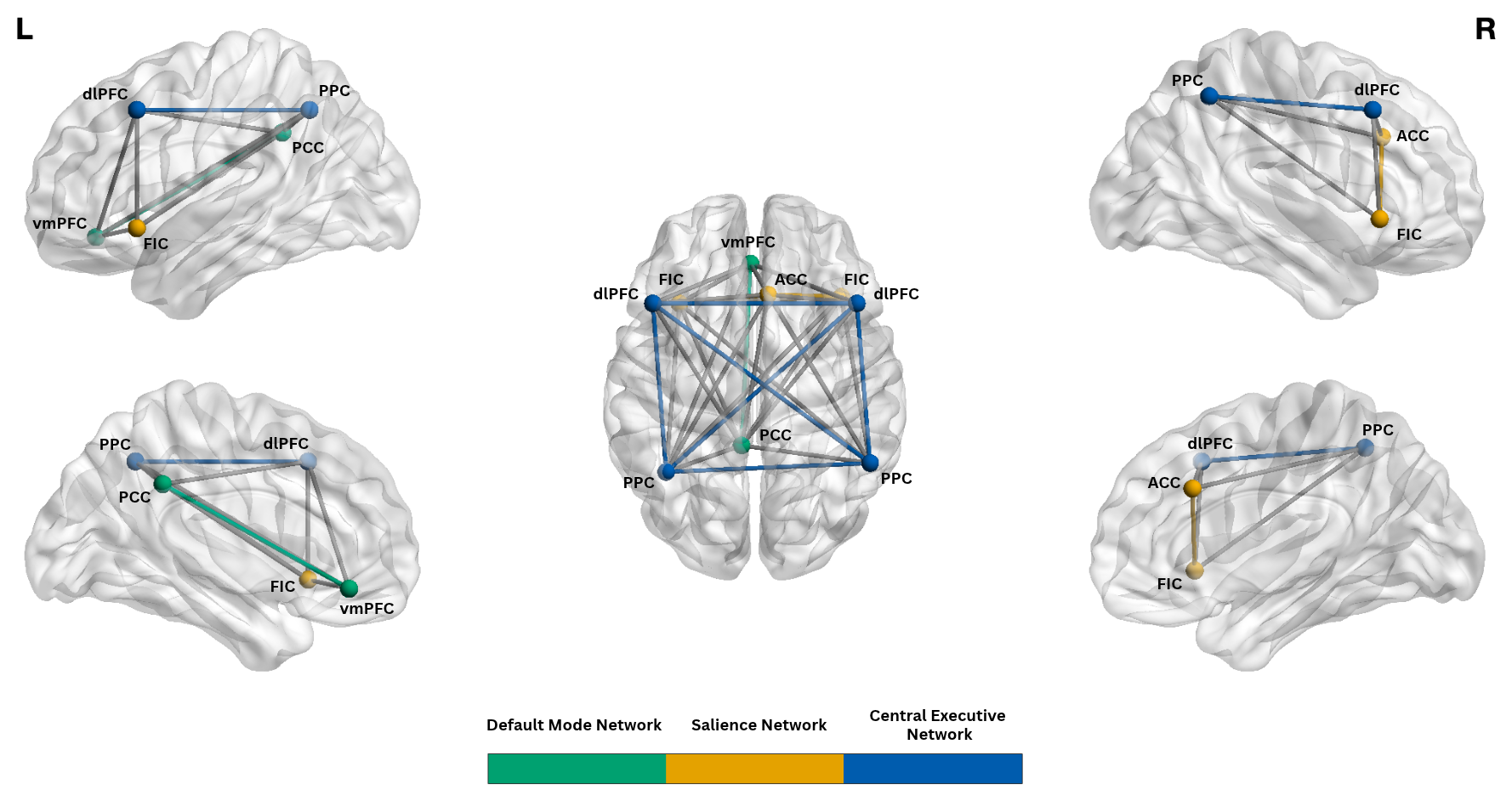

Triple-network nodes and their 36 pairwise connections, shown on a glass brain. Nodes and within-network edges are colored by network (green, DMN; gold, SN; blue, CEN); grey edges connect nodes in different networks.

### Supplementary Material 4

**GWAS Details.** Genome-wide association studies (GWAS) used to compute the six polygenic scores (PGS).

| **Trait** | **Description** | **GWAS** | **Sample size (N)** |
| --- | --- | --- | --- |
| Attention-deficit/hyperactivity disorder (ADHD) | A neurodevelopmental condition characterized by inattention, hyperactivity and impulsivity. | van der Laan et al. (2025) https://doi.org/10.1038/s41588-025-02295-y | 70,593 (EUR) |
| Anxiety | A group of disorders characterized by persistent worry and intense fear (≈4–5% global prevalence). | Strom et al. (2026) https://doi.org/10.1038/s41588-025-02485-8 | 851,685 (EUR) |
| Autism | A neurodevelopmental condition characterized by differences in social communication and restricted, repetitive patterns of behavior and interests (≈1.5% global prevalence). | Grove et al. (2019) https://doi.org/10.1038/s41588-019-0344-8 | 46,351 (EUR) |
| Major depressive disorder (MDD) | A mood disorder characterized by persistent sadness and loss of interest (≈5.7% global prevalence). | Meng et al. (2024) https://doi.org/10.1038/s41588-023-01596-4  Adams et al. (2025) https://doi.org/10.1016/j.cell.2024.12.002 | Combined: 2,960,094  AFR: 198,497  EAS: 382,936  HIS: 377,959  EUR: 2,000,702 |
| Schizophrenia (SCZ) | A chronic psychiatric disorder characterized by positive symptoms (delusions, hallucinations), negative symptoms (anhedonia, avolition) and cognitive deficits (≈0.3% global prevalence). | Trubetskoy et al. (2022) https://doi.org/10.1038/s41586-022-04434-5 | Combined: 320,404  AFR: 10,070  EAS: 30,761  HIS: 4,324  EUR: 275,249 |
| Morning chronotype (sleep timing) | A tendency toward earlier and more consistent sleep timing. | Jones et al. (2019) https://doi.org/10.1038/s41467-018-08259-7 | 697,828 (EUR) |

*Note.* AFR = African; EAS = East Asian; EUR = European; HIS = Hispanic/Latino ancestry. Sample sizes are cases plus controls in the summary statistics used to compute each PGS.

### Supplementary Material 5

**Input and External Validation Clinical Measures.**

***Input Measures***

| **Measure** | **Construct** | **Respondent** | **Input subscales** | **Post hoc summary scores** |
| --- | --- | --- | --- | --- |
| BRIEF | Executive functioning | Parent | Inhibit  Shift  Emotional Control  Initiate  Working Memory  Plan/Organize  Organization of Materials  Monitor | Behavioral Regulation Index  Metacognition Index  Global Executive Composite |
| CBCL | Emotional, behavioral and social problems | Parent | Anxious/Depressed  Withdrawn/Depressed  Somatic Complaints  Social Problems  Thought Problems  Attention Problems  Rule-Breaking Behavior  Aggressive Behavior | Total |
| RBS-R | Restricted and repetitive behaviors | Parent | Stereotyped Behavior  Self-Injurious Behavior  Compulsive Behavior  Ritualistic Behavior  Sameness Behavior  Restricted Interests | Total |
| SRS | Social impairment; restricted and repetitive behaviors | Parent | Social Awareness  Social Cognition  Social Communication  Social Motivation  Restricted Interests and Repetitive Behavior | Total |

*Note.* BRIEF, CBCL and SRS scores are T-scores; RBS-R scores are weighted subscale scores. 27 subscales in total were entered into SNF.

***External Validation Measures***

| **Measure** | **Construct** | **Respondent** | **Scores** |
| --- | --- | --- | --- |
| ADI-R | Reciprocal social interaction; communication; restricted and repetitive behaviors | Parent | Social Total  Communication Total  Restricted and Repetitive Behaviors Total |
| ADOS-2 | Social affect; restricted and repetitive behaviors | Clinician | Calibrated Severity Score  Social Affect  Restricted and Repetitive Behaviors  Total |
| SCQ | Social communication and interaction | Parent | Total |
| Vineland | Adaptive behavior | Parent | Communication  Daily Living Skills  Socialization  Motor Skills  Adaptive Behavior Composite |

*Note.* External validation measures were held out of SNF and used only to validate the clusters.

### Supplementary Material 6

**Theoretical Background for Similarity Network Fusion**

**6.1 Rationale for SNF**

Similarity Network Fusion (SNF) converts Euclidean distance between participants into similarity matrices with graph theory where participants (*V*, vertices) and their similarity to each other (*E*, edge weights) is represented by graph *G* (Wang et al., 2014).

$$G = \left( V, E \right)$$

The similarity between patients can be expressed as the square of the Euclidean distance divided by the average distance between participant *i* and all its neighbors *j* with the scaled exponential similarity kernel in similarity matrix *W*.

$$W\left( i, j \right) = exp\left[ -\frac{\rho^{2}\left( x_{i}, x_{j} \right)}{\mu\varepsilon_{i,j}} \right]$$

Two matrices are simultaneously computed per domain. The P-matrix offers a full kernel global view of each data type and the S-matrix represents a local neighborhood that sparsifies non-neighboring relationships to zero. SNF iteratively updates each modality’s P-matrix by diffusing information from the other modalities’ S-matrix. Participant similarity agreements between data types are propagated in this way with message passing theory. After a sufficient number of iterations, the multimodal matrices converge and are averaged into a single fused affinity matrix. Wang et al. (2014) denotes the optimal number of iterations as *t* = 20, where too few iterations leave matrices only partially fused, and a higher number of iterations than necessary does not affect the converged fused matrix.

**6.2 metaSNF Hyperparameter Traversal**

In addition to performing careful domain-specific feature selection, we utilized metaSNF to execute a systematic, comprehensive grid search of 800 distinct hyperparameter configurations to prevent biasing subtypes through arbitrary parameter selection. We also developed a robust hyperparameter optimization scheme to select the optimal solution. Each hyperparameter configuration set includes the following:

- Alpha: Controls the thickness of the normal distribution, where conversion of distance to similarity is given as the density of the distance at the x-coordinate (range = 0.3–0.8, step size = 0.1)
- *k*: The number of neighbors considered when evaluating how similar each observation is to its nearest neighbors in the local neighborhood (range = 5–30, step size = 1)
- SNF Scheme: Method to input dataframes into SNF
  - Individual (1): Input each dataframe directly into SNF.
  - Two-step (2): First, perform a first round of SNF per user-specified domain, then combine across domains with a second round of SNF. Better feature integration.
  - Domain (3): Concatenate features from each dataframe within each user-specified domain prior to inputting into SNF
- Component Dropout: metaSNF performs a leave-one-out method, intentionally omitting certain dataframes across a grid of feature combinations in the model to account for some input components contributing low local affinity and introducing noise relative to the fused patient-similarity matrix, while other domains may dominate and drive the clustering solution
- Clustering Algorithms: Spectral clustering on the final similarity matrix
  - Eigen-gap Heuristic (1)
  - Rotation Cost Heuristic (2)

Because all input features were continuous, the distance function was set to default Euclidean. Additionally, the number of fusion iterations (*t*) where the domains pass information to each other was set to a default of 20 as recommended by the original SNF paper, where an insufficient number of iterations would not lead to the final converged affinity matrix, but more iterations than necessary will not alter the final clustering solution.

**6.3 metaSNF Representative Solution Selection**

metaSNF then adopts a hierarchical clustering method based on Adjusted Rand Index – a measure of similarity – with ComplexHeatMap() (Caruana et al., 2006) to downsample the number of solutions. The solution with the highest ARI per metacluster is selected as a representative solution.

**6.4 Model Selection**

We performed subsampling-based cluster stability analysis by subsampling 100 times, including a random 80% of the sample, to evaluate solution-level stability and subject-level stability. Solution-level stability was quantified with ARI across 100 subsamples. Subject-level stability was measured with the co-clustering fraction: how often pairs of subjects were clustered together as in the original solution across subsamples.

### Supplementary Material 7

**Abbreviation List.**

| **1KG** | 1000 Genomes Project |
| --- | --- |
| **ABIDE** | Autism Brain Imaging Data Exchange |
| **ACC** | Anterior Cingulate Cortex |
| **ACE** | Autism Centers of Excellence |
| **ADHD** | Attention Deficit/Hyperactivity Disorder |
| **ADI-R** | Autism Diagnostic Interview, Revised |
| **ADOS-2** | Autism Diagnostic Observation Schedule, Second Edition |
| **ADOS-G** | Autism Diagnostic Observation Schedule, Generic |
| **AFR** | African |
| **AFNI** | Analysis of Functional Neuro-Images |
| **AMR** | Admixed American |
| **ARI** | Adjusted Rand Index |
| **ARIA** | Aligning Research to Impact Autism |
| **BRIEF** | Behavior Rating Inventory of Executive Function |
| **CBCL** | Child Behavior Checklist |
| **CEN** | Central Executive Network |
| **dlPFC (L/R)** | Left/Right Dorsolateral Prefrontal Cortex |
| **DMN** | Default Mode Network |
| **E** | Edge Weights |
| **EAS** | East Asian |
| **ENIGMA** | Enhancing Neuro Imaging Genetics through Meta-Analysis |
| **ENIGMA-ASD** | Enhancing Neuro Imaging Genetics Through Meta-Analysis - Autism Spectrum Disorder |
| **EUR** | European |
| **FDR** | False Discovery Rate |
| **FIC (L/R)** | Left/Right Frontoinsular Cortex |
| **FLIRT** | FMRIB’s Linear Image Registration Tool |
| **fMRI** | Functional Magnetic Resonance Imaging |
| **FMRIB** | Functional MRI of the Brain |
| **FSIQ** | Full-Scale IQ |
| **FSL** | FMRIB’s Software Library |
| **GENDAAR** | Gender Exploration of Neurogenetics and Development to Advance Autism Research |
| **GWAS** | Genome-Wide Association Study |
| **HT** | Harvard Trio |
| **ICA-AROMA** | Independent Component Analysis-based Automatic Removal Of Motion Artifacts |
| **INFO** | Imputation Quality Score |
| **MAF** | Minor Allele Frequency |
| **MNI** | Montreal Neurological Institute |
| **MRI** | Magnetic Resonance Imaging |
| **N.S.** | Non-Significant |
| **NDA** | National Institute of Mental Health Data Archive |
| **NDAR** | National Database for Autism Research |
| **PCC** | Posterior Cingulate Cortex |
| **PGC** | Psychiatric Genomics Consortium |
| **PGS** | Polygenic Score |
| **PPC** | Posterior Parietal Cortex |
| **PRS-CS** | Polygenic Risk Score (Continuous Shrinkage) |
| **PRS-CSx** | Polygenic Risk Score (Continuous Shrinkage, Multi-Ancestry) |
| **QC** | Quality Control |
| **RBS-R** | Repetitive Behavior Scale–Revised |
| **ROI** | Region of Interest |
| **rsfMRI** | Resting-State Functional Magnetic Resonance Imaging |
| **SAS** | South Asian |
| **SCQ** | Social Communication Questionnaire |
| **SCZ** | Schizophrenia |
| **SN** | Salience Network |
| **SNF** | Similarity Network Fusion |
| **SNP** | Single Nucleotide Polymorphism |
| **SP** | Seattle Prisma |
| **SRS-2** | Social Responsiveness Scale, Second Edition |
| **ST** | Seattle Trio |
| **TD** | Typically-developing |
| **TOPMed** | Trans-Omics for Precision Medicine |
| **UBT** | UCLA BMC Trio |
| **UCLA** | University of California, Los Angeles |
| **UCT** | UCLA CCN Trio |
| **UP** | UCLA Prisma |
| **UT** | UCLA Trio |
| **V** | Vertices |
| **vmPFC** | Ventromedial Prefrontal Cortex |
| **W** | Similarity Matrix |
| **YT** | Yale Trio |

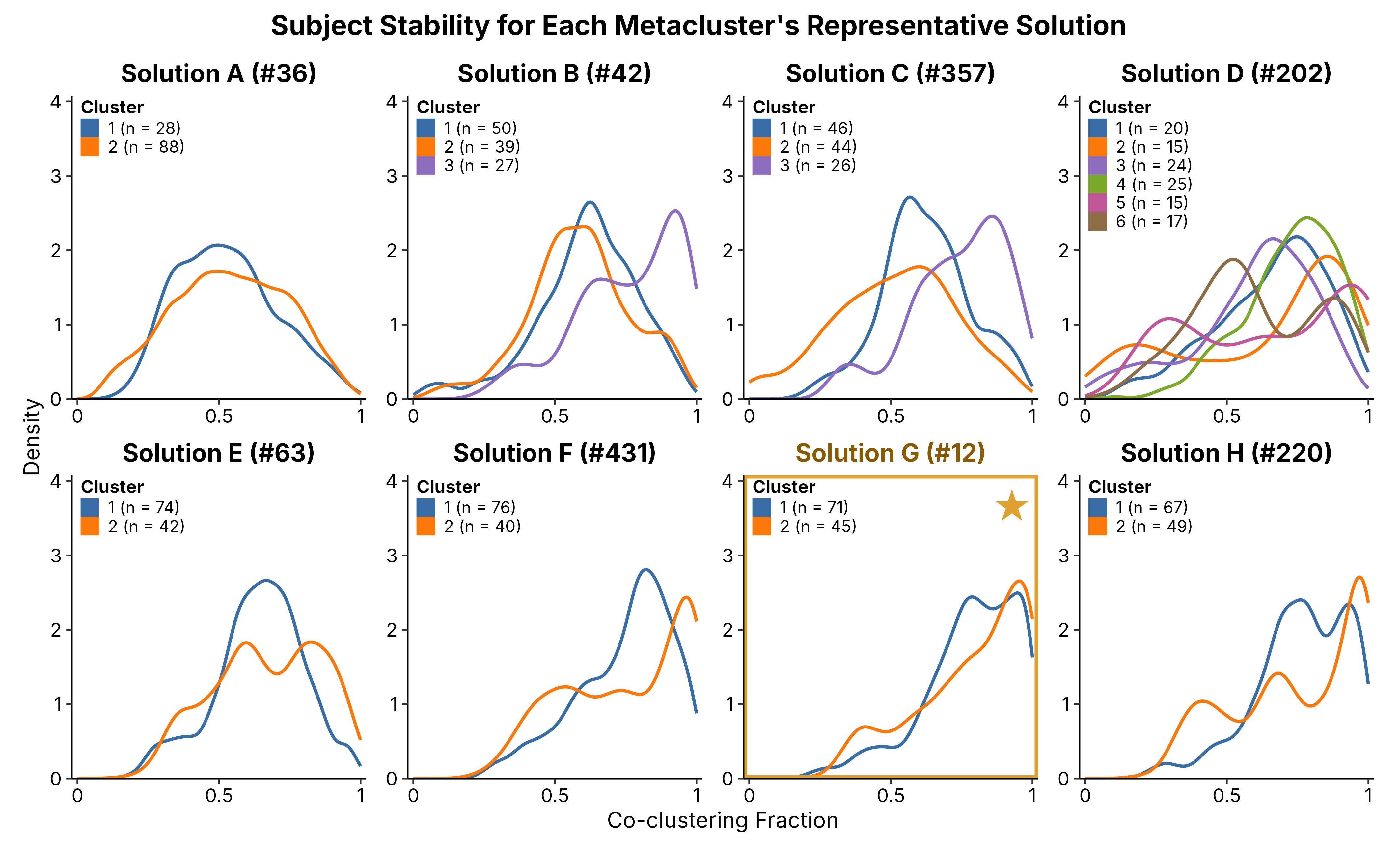

**Supplementary Figure 1. Subject-stability Across Subsamples for Each Representative Solution.** A rightward skew is indicative of higher subject stability, measured by the co-clustering fraction where subject pairs cluster together more frequently over subsamples. Solution G had the highest co-clustering fraction and was selected as the optimal solution based on its top performance on other measures as well.

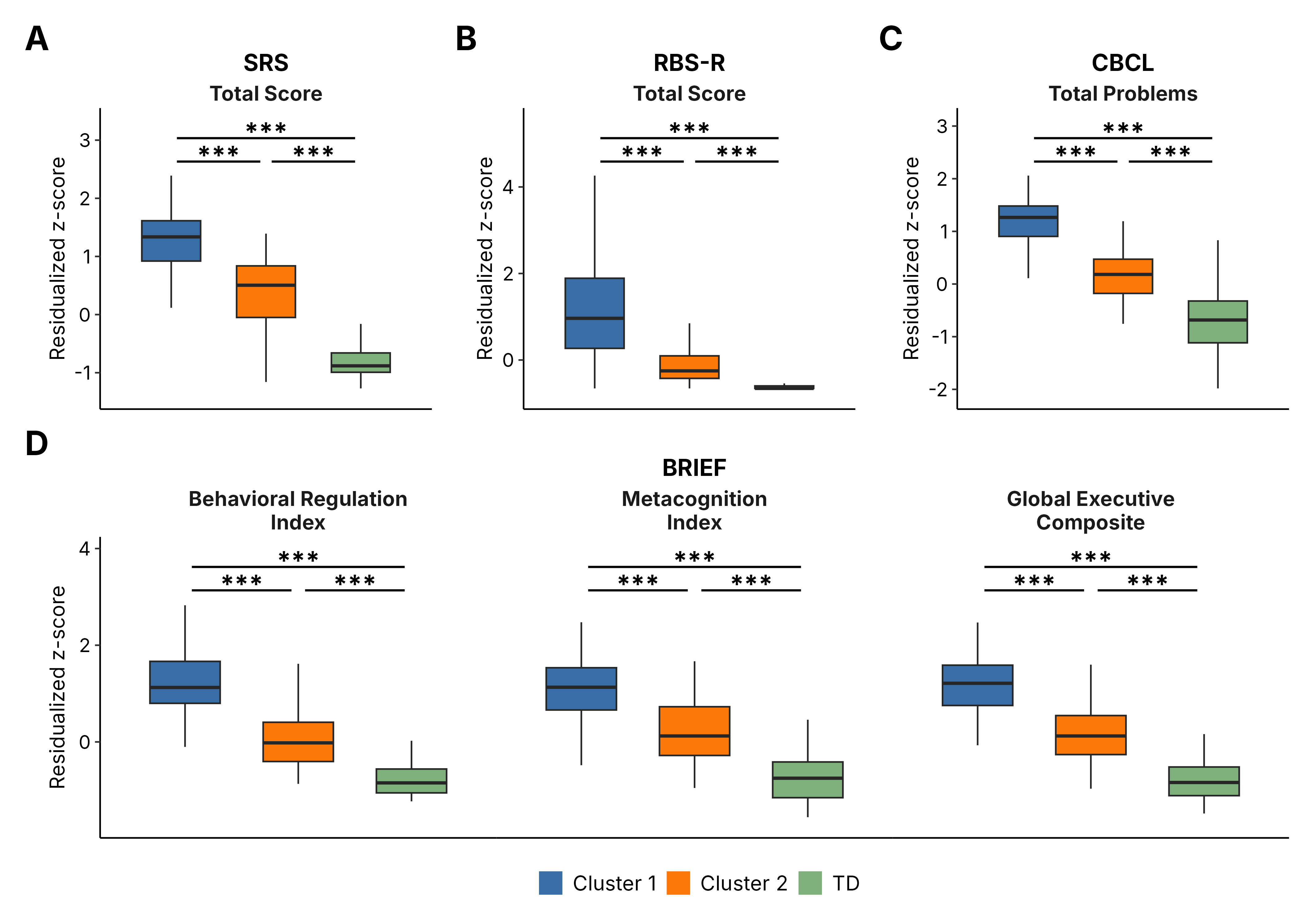

**Supplementary Figure 2. Clinical Summary Scores by Autism Subtype.** Boxplots show core autism symptoms (A) SRS Total, (B) RBS-R Total alongside co-occurring psychopathology and behavioral challenges, (C) CBCL Total Problems, (D) BRIEF Behavioral Regulation Index, Metacognition Index, and Global Executive Composite. Scores follow a consistent graded pattern on all six measures, where higher scores indicate more impacted behavior: Cluster 1 > Cluster 2 > TD, with all pairwise comparisons significant (q < 0.001). Because the summary scores are composites of the subscales used as SNF inputs, they are intended to characterize rather than validate them independently (see Figure 4). *** q < .001.

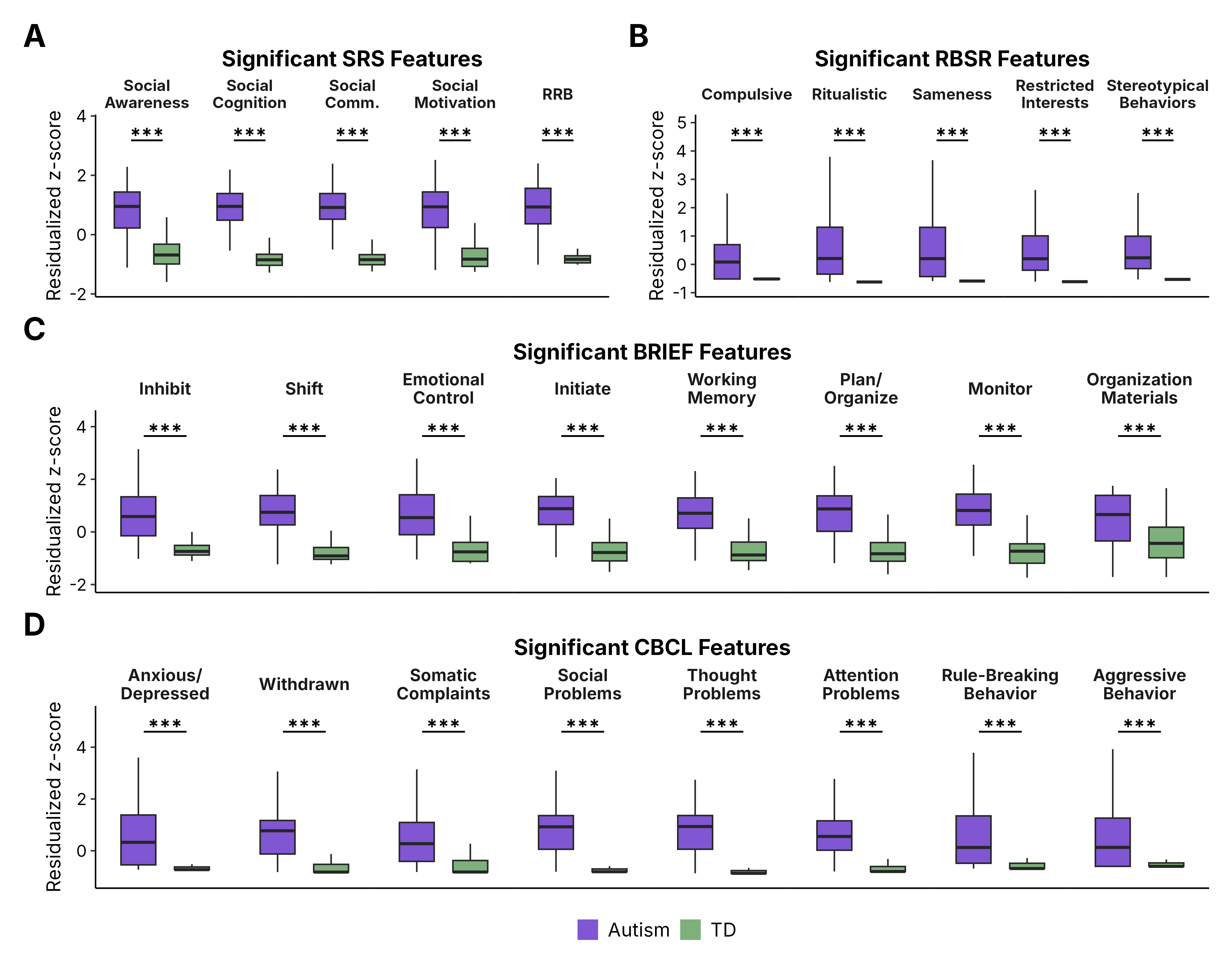

**Supplementary Figure 3. Behavioral Characterization Across Diagnostic Groups.** Boxplots show core autism symptoms (A) SRS and (B) RBS-R alongside co-occurring psychopathology and behavioral challenges from the (C) BRIEF and (D) CBCL in a canonical case-control analysis. Results confirm the expected direction, where the autism group has significantly elevated behavioral challenges compared to the TD group with all comparisons significant *** q<0.001.
